# DNA Looping Reveals a Sliding Inch-worm Mechanism for Dimeric UvrD-family Helicase Translocation

**DOI:** 10.64898/2026.12.17.774886

**Authors:** Kacey N. Mersch, Binh Nguyen, Timothy M. Lohman

## Abstract

DNA helicases are ATP-dependent motor proteins that translocate unidirectionally along single-stranded (ss) DNA and unwind duplex DNA during replication, recombination and repair. Processive DNA helicases unwind DNA by coupling ATP binding and hydrolysis with directional translocation along DNA. UvrD-family helicases are Superfamily 1A enzymes that function as dimers to unwind duplex DNA processively, however, the mechanism of dimer translocation is unknown. Using combined single-molecule optical tweezers and fluorescence microscopy, we examined ssDNA translocation of *B. stearothermophilus* PcrA and *E. coli* UvrD dimers. We observe during processive ssDNA translocation that dimers, but not monomers, can form large ssDNA loops ranging from 70-2000 nucleotides. DNA looping is force-dependent, as rates and processivities decrease with higher tension on the DNA. Our results indicate that during ssDNA looping, both dimer subunits maintain continuous contact with the DNA supporting a sliding inch-worm mechanism in which the same subunit remains as the leading subunit, but translocates faster than the trailing subunit.

## Introduction

DNA helicases are nucleic acid motor proteins that couple ATP hydrolysis to processively separate (unwind) the two strands of duplex DNA during genome maintenance activities such as DNA replication, repair, recombination and transcription(1–3). Helicases are organized in six superfamilies (SF)(4), with SF3-6 enzymes functioning as hexamers(5), whereas SF1 and SF2 enzymes function as monomers or dimers(6, 7). A further designation indicates ssDNA translocation directionality of 3’ to 5’ (A) or 5’ to 3’ (B)(2). The UvrD-family helicases are SF1A enzymes(2) that possess four subdomains (1A, 2A, 1B, and 2B)(8–10). The 1A and 2A sub-domains bind ATP at their interface and contain the motor activity, while the 2B sub-domain plays a regulatory role(11, 12). Monomers of UvrD-family enzymes can translocate processively along ssDNA(13–17), but are not processive helicases due to an auto-inhibitory interaction of the 2B sub-domain(11, 12) that is relieved by dimerization(18–24). Recent structures of the monomeric and dimeric forms of the UvrD-family helicase UvrD1 from *Mycobacterium tuberculosis (Mtb)* suggest that the auto-inhibition of the monomer results from interaction of the 2B sub-domain with the duplex DNA at the 3’-ss/ds DNA junction(22, 25). *Mtb* UvrD1 dimer formation occurs via a native disulfide bond formed between the 2B sub-domains of each subunit(25, 26) resulting in rotation of the 2B sub-domains that activates the helicase by preventing auto-inhibition(22, 25). The structurally similar UvrD-family helicases, *E. coli* UvrD, *E. coli* Rep and *B. stearothermophilus* PcrA, also are activated by forming non-covalent dimers using the same 2B domain interface as in the *Mtb* UvrD1 dimer(25, 27). However, upon placing a cysteine in the 2B sub-domains of UvrD, Rep and PcrA at the equivalent position of the native cysteine in *Mtb* UvrD1, covalent dimers of UvrD, Rep and PcrA can form that are constitutively active helicases(25, 27).

Recent single molecule experiments have shown that covalent *E. coli* UvrD dimers translocate along ssDNA with similar rates as UvrD monomers, but possess much higher processivity than monomers resulting from a slower dissociation of the dimer due to its two subunits(28). However, the mechanism by which a dimeric SF1A helicase translocates along ssDNA is not known. Two possibilities need to be considered. One is a rolling or hand-over-hand mechanism (**Figure 1A**) in which the two subunits alternate roles as the lead and trailing subunit(29, 30). This mechanism requires that subunits alternately detach and rebind the DNA. Such a mechanism is used for kinesin dimer translocation along microtubules(31–33) and myosin-V dimer translocation along actin(34). The other is an inch-worm mechanism (**Figure 1B**) in which the same subunit remains as the lead subunit throughout the translocation cycle(30, 35). Using single molecule optical tweezers, we present evidence that UvrD-family dimers can translocate along ssDNA using a sliding inch-worm mechanism in which both subunits slide along the ssDNA, but with different rates, resulting in the formation of large ssDNA loops as they translocate.

**Figure 1.**
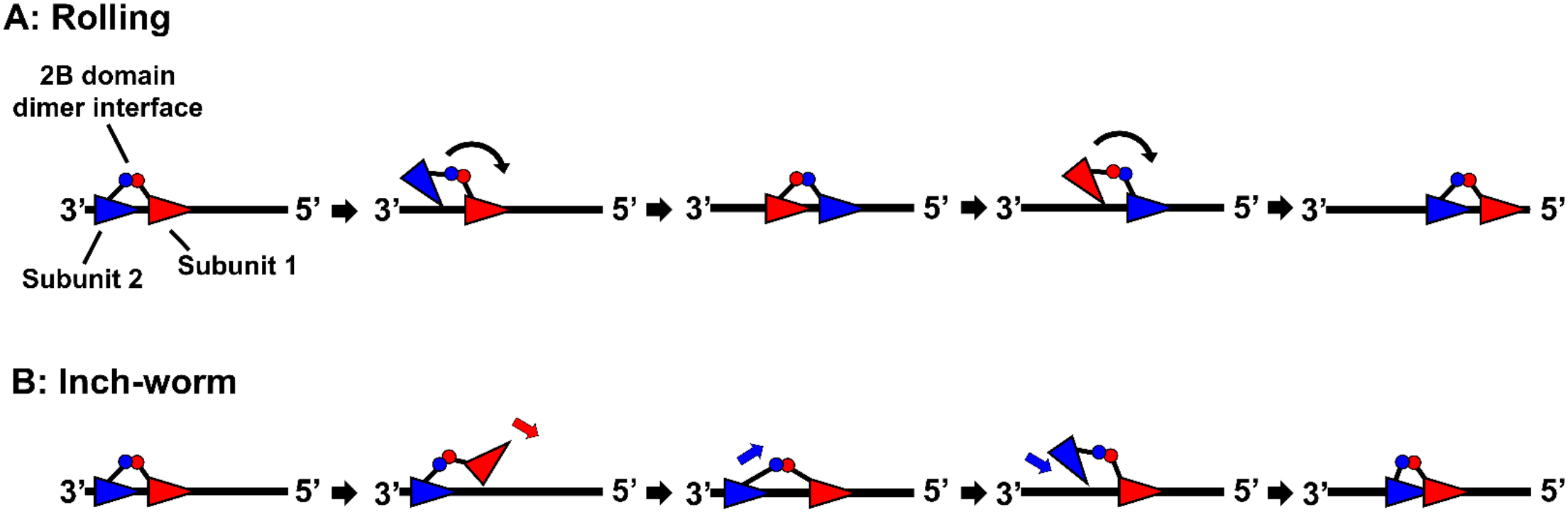
Rolling (Hand-over-hand) vs. Inch-worm mechanisms for ssDNA translocation of dimers.

## Results

### Crosslinked PcrA(S425C) dimers are constitutively active helicases

PcrA(S425C) dimers containing a disulfide crosslink between the 2B sub-domains of each subunit were purified as described(27) (see **Materials and Methods**). We first examined duplex DNA unwinding by crosslinked PcrA(S425C) dimers by performing single DNA molecule optical tweezers experiments using a LUMICKS C-Trap as described(28) and depicted in **Figure 2A** (see also **Figures S1A and S1B**). A 5,005 nucleotide (nt) gap was introduced into a 17,853 bp DNA with 3x-biotin tags on each of the 5’-ends of the DNA used to attach the ends to two streptavidin-coated beads that were then immobilized within the two optical traps, one stationary (S) and one mobile (M) (**Figure 2A**). A rightward shift in the force-extension profiles of the DNA confirmed ssDNA gap formation (**Figure S1C**). The DNA, under constant tension of 10 pN, was then moved into a channel of the flow cell containing Buffer T20-20, 0.5 mM ATP, 1 mM MgCl_2_ and 3-5 nM of PcrA(S425C) containing ∼80% crosslinked dimer. PcrA is a 3’ to 5’ helicase and thus any helicase activity would result in unwinding of the 6,396 bp DNA duplex and would be detected as movement of the mobile bead away from the stationary bead due to the conversion of dsDNA into ssDNA as depicted in **Figure 2A**. The number of bp unwound can be calculated by comparing the distance moved by the mobile bead to the total distance change for complete unwinding of the 6,396 bp segment as described (see **Materials and Methods** and **Figure S1D** and **Eq.** (**3**)). The DNA construct also contains an ATTO-647N fluorophore (red dot in **Figure 2A**) within the duplex DNA, 177 bp from the 5’-ss/dsDNA junction, which identifies the orientation of the DNA.

**Figure 2.**
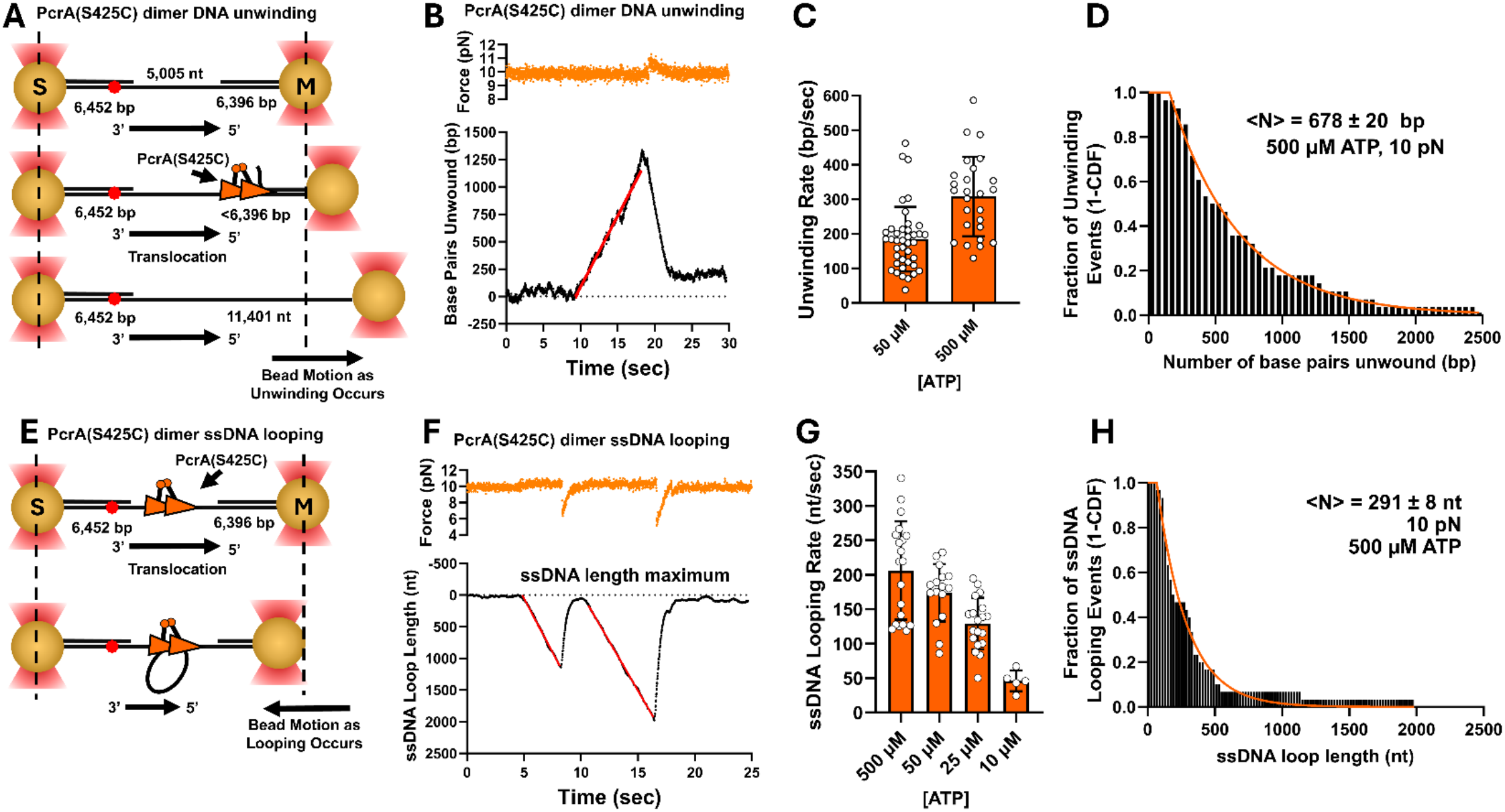
Crosslinked PcrA(S425C) dimers are constitutive helicases and can form ssDNA loops during translocation. **(A)**-Schematic of LUMICKS C-Trap single molecule experiment showing outward movement of the mobile bead as a result of DNA unwinding by PcrA(S425C) covalent dimers. **(B)** – Example trace showing one event in which > 1400 bp of DNA are unwound by a single PcrA(S425C) covalent dimer at 10 pN. The top (orange) trace shows the transient change in force corresponding to the DNA unwinding event. **(C)** – DNA unwinding rates of 184 ± 94 bp/sec at 50 μM ATP **(N = 40 events)** and 308 ± 115 bp/sec at 500 μM ATP **(N = 26 events)**. **(D)** - Fraction of PcrA(S425C) dimers catalyzed DNA unwinding events as a function of the number of base pairs unwound (500 µM ATP) fit to **Eq.** (**4**) yielding the average number of bp unwound, <N> = 678 ± 20 bp. **(E)** - Schematic of LUMICKS C-Trap single molecule experiment showing inward movement of the mobile bead as a result of ssDNA looping by PcrA(S425C) covalent dimers. **(F)** - Example trace showing two events in which > 1000 nt and ∼2000 nt of ssDNA loops are formed by a single PcrA(S425C) covalent dimer at 10 pN. The top (orange) trace shows the transient change in force corresponding to the ssDNA looping events. **(G)** – Dependence of the rates of ssDNA looping on [ATP], 500 μM ATP **(N = 20 events),** 50 μM ATP **(N = 16 events),** 25 μM ATP **(N = 19 events),** 10 μM ATP **(N = 5 events)**. **(H)** – Fraction of ssDNA looping events for PcrA(S425C) dimers as a function of ssDNA loop size fit to a single exponential function (**Eq.** (**4**)) yielding an average loop size, <N> = 291 ± 8 nt at 500 µM ATP.

Multiple DNA unwinding events by individual crosslinked PcrA(S425C) dimers were observed. **Figure 2B** shows an example in which a crosslinked PcrA(S425C) dimer unwinds nearly 1,400 bp. Upon dissociation of the dimer, the DNA rapidly rehybridizes partially. Data in **Figure 2B** (orange) shows that the force remains constant at 10 pN during DNA unwinding until the helicase dissociates resulting in partial DNA rehybridization causing the bead to deflect inward accompanied by recovery of the 10 pN force on the DNA. No such DNA unwinding events are observed in the absence of ATP or upon inclusion of reducing agent in the buffer which reduces the disulfide bond yielding a fully monomeric population(27), although monomers retain ssDNA translocation activity. All DNA unwinding events collected are shown in **Figures S2** (50 µM ATP) and **S3** (500 µM ATP). **Figure 2C** displays the rates of DNA unwinding from each individual event with an average of 184 ± 94 bp/sec at 50 µM ATP **(Table S1)** and 308 ± 115 bp/sec at 500 µM ATP (**Table S1**) indicating that the DNA unwinding rate is ATP dependent. **Figure 2D** plots the fraction of DNA unwinding events as a function of the number of bp unwound. These data were fit to a single exponential decay preceded by a plateau **(Eq.** (**4**)) to obtain the average DNA unwinding processivity, at 50 uM ATP <N> = 404 ± 15 bp and at 500 µM ATP <N> = 678 ± 20 bp **(Table S2** and **Figure S4).** The DNA rehybridization rates after DNA unwinding were independent of [ATP] (**Figures S2, S3** and **S5**) and faster than ssDNA translocation rates, suggesting that rehybridization is unrelated to strand switching by the helicase.

### Crosslinked PcrA(S425C) dimers can form ssDNA loops during translocation

Interestingly, using the same experimental design in **Figure 2A**, we often observed repeated transient inward deflections of the mobile bead in the presence of crosslinked PcrA(S425C) dimers, but not monomers (**Figure 2F**). As depicted in **Figure 2E**, we attribute this to PcrA(S425C) dimer dependent shortening of the gapped ssDNA due to formation of a ssDNA loop. **Figure 2F** shows a crosslinked PcrA(S425C) dimer creating a 1,200 nt long ssDNA loop in one event followed by an almost 2,000 nt long ssDNA loop in a second event. **Figure 2F** (orange) shows that the force remains constant at 10 pN during ssDNA loop formation, but drops precipitously upon loop loss as the bead moves outward restoring the 10 pN tension on the DNA. DNA looping was only observed with PcrA(S425C) dimers and not monomers (**Figure S6**). Rates of ssDNA looping **(Table S1)** were ATP-dependent (**Figure 2G** and **Figures S7-S10**) and could be fit with a Michaelis-Menten constant of 18 ± 4 µM (**Figure S11**). **Figure 2H** plots the fraction of ssDNA looping events as a function of ssDNA loop size, with the range of loops formed between 70-2000 nts, yielding an average loop size, <N> = 291 ± 8 nt **(Table S2)** at 500 µM ATP. **Figure S12** and **Table S2** show that the ssDNA loop size decreases with decreasing [ATP]. We also find that both the rate and loop size decrease at higher forces. At 20 pN (500 µM ATP), the average loop size is <N> = 181 ± 5 nt **(Table S2)** and the rate of loop formation is 46 ± 14 nt/sec (**Table S1)**. All ssDNA looping events obtained at 20 pN are shown in **Figure S13**. The rate of loop loss is ATP independent and faster than the rate of loop formation suggesting that loop dissolution is unrelated to enzyme translocation activity (**Figure S14**).

### Both subunits of PcrA(S425C) dimers actively translocate during ssDNA loop formation

We next performed experiments on a fully ssDNA (20,452 nt), depicted in **Figure 3A**, with Cy3 labeled FY-PcrA(S425C) dimers in order to simultaneously monitor ssDNA translocation of the dimer and ssDNA looping. Importantly, since PcrA monomers also have ssDNA translocase activity, we performed these experiments with Cy3-FY-PcrA(S425C) samples that were >97% dimeric as confirmed by analytical ultracentrifugation (**Figure S15**). The ssDNA, held at a force of 10 pN, was moved into a channel of the flow cell containing Cy3-FY-PcrA(S425C) dimer in Single Molecule Imaging Buffer with 500 μM ATP and kymographs were created while exciting the Cy3-labeled protein with a 532 nm laser (see **Materials and Methods**). The Cy3-FY-PcrA(S425C) dimers showed identical DNA unwinding properties as unlabeled PcrA(S425C) dimers (see **Figures S16, S17** and **Tables S1** and **S2**).

**Figure 3.**
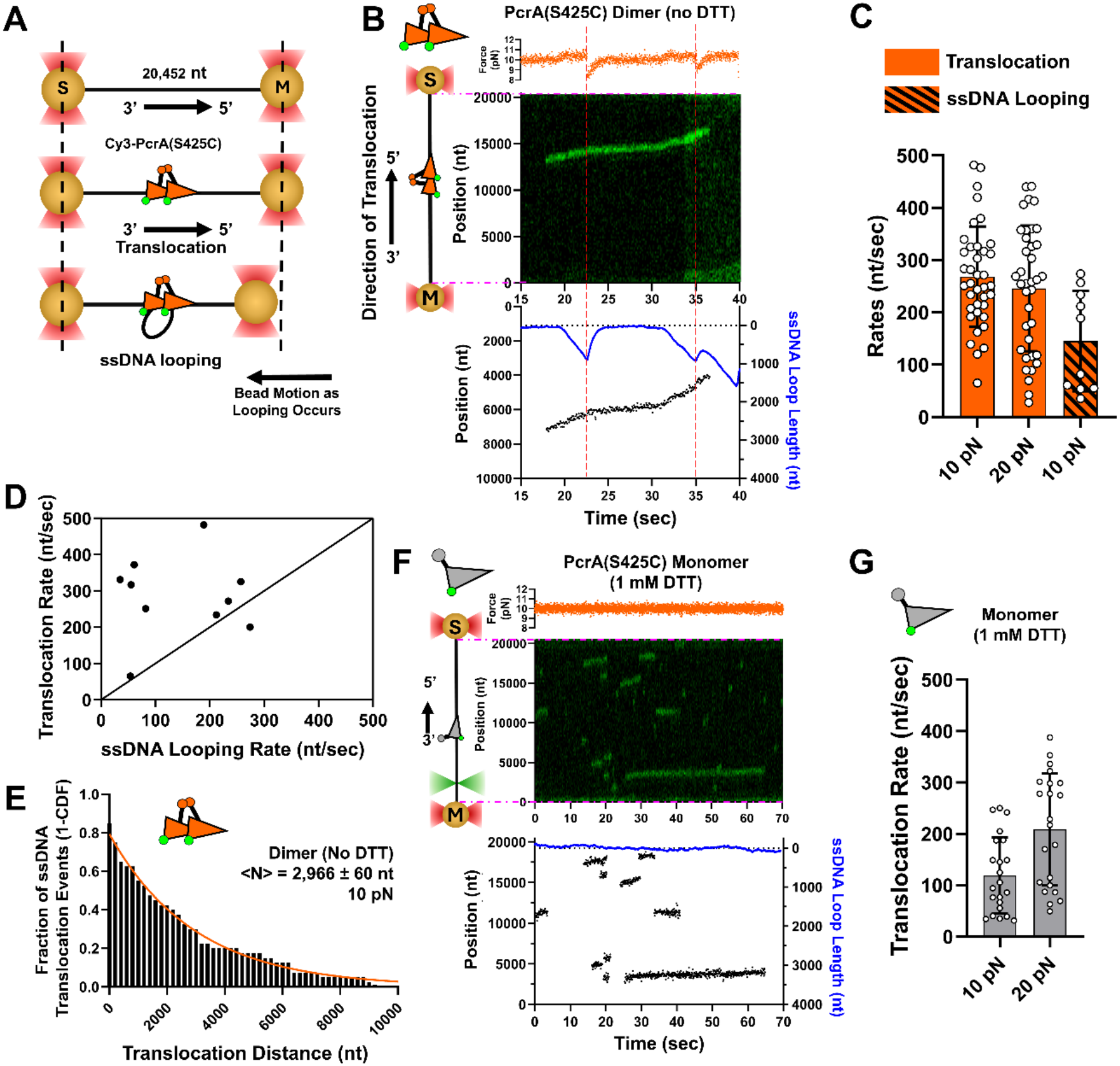
Simultaneous monitoring of ssDNA translocation and DNA looping by PcrA dimers. **(A)**-Schematic of LUMICK C-Trap experiment to simultaneously monitor Cy3-FY-PcrA(S425C) dimer translocation and ssDNA looping on a fully ssDNA (20,452 nts). **(B)** – Middle panel – kymograph (green) showing 3’ to 5’ directional translocation of a single Cy3-FY-PcrA(S425C) dimer along the ssDNA towards the static bead in Single Molecule Imaging Buffer plus 500 μM ATP under a constant force of 10 pN applied to the ssDNA using a force-clamp. Bottom panel- kymograph (black) of one PcrA dimer translocating along ssDNA while forming ssDNA loops (blue curve). Top panel (orange) – transient force change during the experiment. The vertical dashed lines show the times at which a large ssDNA loop is lost due to one subunit detaching from ssDNA, but then re-attaching to continue forming a larger ssDNA loop. **(C)** – ssDNA translocation rates at 500 μM ATP with the DNA held at 10 pN (269 ± 96 nt/sec) (N = 38 events) and 20 pN (246 ± 120 nt/sec) (N = 37 events) and the rates of ssDNA looping at 500 µM ATP and 10 pN (145 ± 96 nt/sec) (N = 10 events) which are significantly slower than ssDNA translocation in the absence of looping. **(D) –** Simultaneous measurements of ssDNA translocation rate and ssDNA looping rate for 10 events. The points would fall on the straight line if the rates were equal. **(E)** -Fraction of PcrA(S425C) dimers translocation events as a function of translocation distance fit to a single exponential function (**Eq.** (**5**)) yielding an average translocation distance, <N> = 2,966 ± 50 nt at 500 µM ATP. **(F)** - Middle panel – kymograph (green) showing 3’ to 5’ directional translocation of Cy3-FY-PcrA(S425C) monomers (1 mM DTT) along the ssDNA towards the static bead in Single Molecule Imaging Buffer plus 500 μM ATP under a constant force of 10 pN applied to the ssDNA using a force-clamp. Bottom panel-kymograph (black) of PcrA monomers translocating along ssDNA with no ssDNA loops being formed (blue curve). Top panel (orange) – no transient force change is observed during the experiment indicating no ssDNA loop formation by monomers. **(G)** – Rates of PcrA(S425C) monomers (+ 1 mM DTT) at 10 pN (119 ± 74 nt/sec) (N = 22 events) and 20 pN (209 ± 109 nt/sec) (N = 22 events).

**Figure 3B** shows a representative kymograph (green) for ssDNA translocation by a single Cy3-FY-PcrA(S425C) dimer. Simultaneous ssDNA loop formation (blue) by that dimer along with its translocation (black kymograph) are shown in the lower panel, and the tension on the ssDNA during the experiment is shown in the upper panel. The lower panel shows that the crosslinked Cy3-PcrA(S425C) dimer translocates (black kymograph) for a few seconds without DNA loop formation (between 17-19 sec), but then begins to form a ∼900 nt long ssDNA loop (between 19-22.5 sec) (blue data) while continuing to translocate at a similar rate. To maintain a constant force, loop formation causes the mobile bead to move inward towards the stationary bead. The vertical red dashed lines indicate the moment the ssDNA loop is lost, accompanied by an abrupt decrease in the force on the DNA that causes the mobile bead to move away from the stationary bead to re-establish 10 pN of tension on the ssDNA. Note that in this example, the PcrA dimer does not fully dissociate from the ssDNA when the ssDNA loop is lost. After loop loss, the dimer resumes ssDNA translocation but at a slower rate (time 22.5-30 seconds) and without loop formation. At ∼30 sec, the rate of ssDNA translocation increases and formation of another loop is initiated. A few seconds later the dimer partially releases the ssDNA loop again, but then re-initiates looping at the same time as the Cy3-fluorophore undergoes photobleaching at 36.5 seconds. Importantly, if one subunit were immobilized on the ssDNA, we would not observe dimer movement via the Cy3 fluorescence signal. Other examples of simultaneous ssDNA translocation and ssDNA looping are shown in **Figure S18**. These data establish that both dimer subunits translocate along ssDNA during ssDNA loop formation.

**Figure 3C** shows the rates for each PcrA dimer ssDNA translocation event at 500 µM ATP. These are independent of force with average rates of 269 ± 96 nt/sec at 10 pN **(Table S1)** and 246 ± 120 nt/sec at 20 pN **(Table S1)**. Interestingly, the rates of ssDNA translocation during looping (285 ± 111 nt/sec) are the same as when no looping is observed (263 ± 91 nt/sec). **Figure 3C** also shows that the average rates of ssDNA looping at 500 µM ATP and 10 pN (145 ± 96 nt/sec (**Table S1**)) are significantly slower than ssDNA translocation under the same conditions. **Figure 3D** shows this rate difference directly in a plot of ssDNA translocation rate vs. ssDNA looping rate, measured simultaneously for 10 individual events. **Figure 3E** plots the fraction of ssDNA translocation events vs. translocation distance for Cy3-FY-PcrA(S425C) dimers at 10 pN, yielding an average processivity of <N> = 2,966 ± 60 nt (**Table S2**). While dimer ssDNA translocation rates are the same at 10 and 20 pN **(Figure 3C)**, processivity is slightly enhanced at 20 pN, <N> = 3,552 ± 93 nt (**Table S2; Figures S19A**). In contrast, ssDNA translocation by monomeric Cy3-FY-PcrA(S425C), formed by addition of reducing agent (1 mM DTT), is much less processive than dimers. **Figure 3F** (middle panel) shows that monomers translocate only short distances at 10 pN. Importantly, we never observed ssDNA loop formation by PcrA monomers. **Figures S19B & C** quantifies the processivities of the monomer (500 µM ATP), with <N> = 483 ± 18 nt (**Table S2**) at 10 pN and <N> = 948 ± 46 nt (**Table S2**) at 20 pN. Crosslinked PcrA dimers exhibit six-fold greater processivity than monomers.

We assessed the relative frequency of ssDNA loop formation by determining the relative amount of time a translocating Cy3-FY-PcrA(S425C) dimer is associated with loop formation. Loops are formed only 0.7% of the time at 20 pN, 6% at 10 pN, and 14% at 5 pN, increasing exponentially with decreasing force, consistent with theoretical considerations(36). Extrapolation of these data to zero force suggests that ssDNA loops should form ∼32% of the time during dimer translocation (**Figure S20).** Monomeric Cy3-FY-PcrA(S425C) ssDNA translocation rates at 500 µM ATP are shown in **Figure 3G**, with 119 ± 74 nt/sec (**Table S1**) at 10 pN and 209 ± 109 nt/sec (**Table S1**) at 20 pN. The rates of ssDNA translocation are significantly faster for the dimer than the monomer at 10 pN. This suggests that some subunit communication occurs within the dimer that affects the rate of translocation(24, 35). However, dimer and monomer ssDNA translocation rates are similar at 20 pN.

### ssDNA loop loss can result from release of a leading or trailing dimer subunit

Our observation that a single PcrA dimer can form ssDNA loops as it translocates indicates that both subunits must maintain contact with the DNA during loop formation and that the lead subunit translocates faster than the trailing subunit. Our experiments also indicate that ssDNA loops can be lost even though the PcrA dimer remains bound to the ssDNA suggesting that one subunit can transiently detach from the ssDNA. Furthermore, our data provide evidence that loop loss can occur due to transient detachment of either the lead or trailing subunit. We conclude this from our observations that upon loop loss the position of a fluorescent dimer on the DNA can do one of three things: (1)-remain unchanged, (2)-rapidly jump ahead of its position on the DNA upon loop loss, or (3)-rapidly jump behind its position on the DNA upon loop loss. We observe all three types of events as described below and in **Figure 4**.

**Figure 4.**
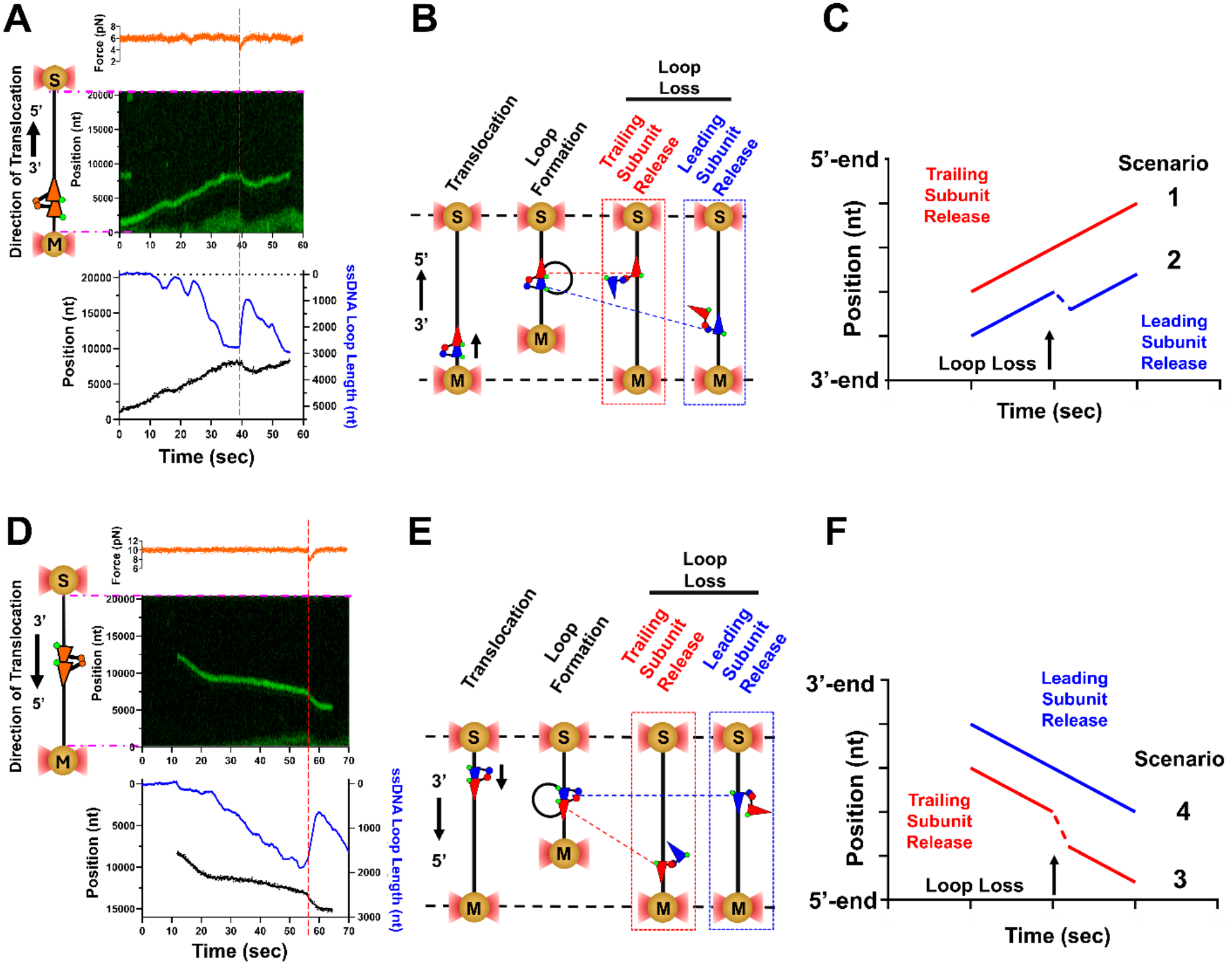
ssDNA loop loss results from detachment of a leading or trailing dimer subunit. **(A)** – Schematic of LUMICKS C-Trap experiment to simultaneously monitor Cy3-FY-PcrA(S425C) dimer translocation and ssDNA looping on a fully ssDNA (20,452 nts) for the case where the fluorescent dimer is translocating toward the static bead. Middle panel -kymograph (green) showing 3’ to 5’ directional translocation of a single Cy3-FY-PcrA(S425C) dimer along the ssDNA towards the static bead in Single Molecule Imaging Buffer plus 500 μM ATP under a constant force of 6 pN applied to the ssDNA using a force-clamp. Bottom panel-kymograph (black) of PcrA dimer translocation along with the ssDNA loop size (blue curve). Top panel (orange) – transient force change during the experiment. The vertical dashed line shows the time at which a large ssDNA loop is lost resulting in the backward jump of the PcrA dimer due to the transient detachment of the leading subunit. **(B)** – Schematic of the two expected behaviors when a fluorescent dimer is moving with 3’ to 5’ directionality toward the static bead and a ssDNA loop is lost. Transient detachment of the trailing subunit does not change the position of the dimer with respect to the static bead (scenario 1 in panel **(C)**), whereas transient detachment of the leading subunit results in a backward jump of the dimer (scenario 2 in panel **(C)**). **(D)** - Schematic of LUMICKS C-Trap experiment to simultaneously monitor Cy3-FY-PcrA(S425C) dimer translocation and ssDNA looping on a fully ssDNA (20,452 nts) for the case where the fluorescent dimer is translocating away from the static bead. Middle panel - kymograph (green) showing 3’ to 5’ directional translocation of a single Cy3-FY-PcrA(S425C) dimer along the ssDNA away from the static bead in Single Molecule Imaging Buffer plus 500 μM ATP under a constant force of 10 pN applied to the ssDNA using a force-clamp. Bottom panel-kymograph (black) of PcrA dimer translocation along with the ssDNA loop size (blue curve). Top panel (orange) – transient force change during the experiment. The vertical dashed line shows the time at which a large ssDNA loop is lost resulting in the forward jump of the PcrA dimer due to the transient detachment of the trailing subunit. **(E)** - Schematic of the two expected behaviors when a fluorescent dimer is moving with 3’ to 5’ directionality away from the static bead and a ssDNA loop is lost. Transient detachment of the leading subunit does not change the position of the dimer with respect to the static bead (scenario 4 in panel **(F)**), whereas transient detachment of the trailing subunit results in a forward jump of the dimer (scenario 3 in panel **(F)**).

When discussing movement of the dimer after loop loss the direction of dimer translocation relative to the stationary bead must be considered. Trapping of a DNA between the two beads can occur in two orientations with respect to the ssDNA polarity as depicted in **Figure 4B** and **4E**. When dimers translocate in the 3’ to 5’ direction toward the stationary bead (**Figure 4B**), upon loop loss the dimer will jump backward relative to the stationary bead if the lead subunit detaches (scenario 2 in **Figure 4C**), while the dimer will remain at its position relative to the stationary bead if the trailing subunit detaches (scenario 1 in **Figure 4C**). Schematics of the resulting kymographs for these two cases are depicted in **Figure 4C**. The kymograph in **Figure 4A** shows the backward movement of the fluorescently labeled PcrA dimer upon partial loss of the almost 3,000 nt loop, indicating the leading subunit of the dimer has transiently detached from the ssDNA while the trailing subunit remains bound (scenario 2). In contrast, the kymograph in **Figure 3B** shows that the position of the PcrA dimer does not change upon loss of the ∼900 nt long ssDNA loop, indicating transient detachment of the trailing subunit (scenario 1).

When dimers translocate in the 3’ to 5’ direction away from the stationary bead (**Figure 4E**), upon loop loss the dimer will jump ahead relative to the stationary bead if the trailing subunit detaches (scenario 3 in **Figure 4F**) while the dimer will remain at its position relative to the stationary bead if the lead subunit detaches (scenario 4 in **Figure 4F**). The expected kymographs for these two cases are shown schematically in **Figure 4F**. The kymograph in **Figure 4D** illustrates the behavior when a labeled dimer translocating, 3’ to 5’, in the direction away from the stationary bead loses the ssDNA loop due to detachment of the trailing subunit (scenario 3). Additional kymographs in **Figures S18** and **Figures S21**, at 10 and 20 pN, respectively, show that ssDNA loop loss can occur via detachment of either the lead or trailing subunit, although we observe a higher detachment of the trailing subunit at 10 pN and 20 pN (13 of 16 events).

### Covalent and non-covalent *E. coli* UvrD dimers also form ssDNA loops

In our previous studies of covalent UvrD(R421C) dimer ssDNA translocation using the same methods we did not observe evidence for ssDNA looping(28). However, those experiments were carried out at 10 pN of force and since ssDNA looping is highly force dependent we re-examined ssDNA translocation of covalent UvrD(R421C) dimers as well as non-covalent UvrD dimers at a lower force.

The kymograph in **Figure 5A** shows that crosslinked Cy3-FY-UvrD(R421C) dimers can form ssDNA loops at internal sites on the ssDNA held at a constant force of 5 pN. In the first 30 seconds of the kymograph, multiple crosslinked dimers are seen translocating along the 20,452 nt ssDNA after which multiple internal ssDNA loops begin to form. Between 30-47 seconds the mobile bead begins to move inward towards the static bead due to loop formation (blue curve), while the force remains constant at 5 pN (black line). At the 47 second mark, the constant force feedback was removed, and the mobile bead was moved outward at a constant rate resulting in an increase in force on the DNA, thus extending the ssDNA. The increased tension on the ssDNA caused a rupture in some of the ssDNA loops at ∼55 seconds (Rip 1 in **Figure 5A**), resulting in a decrease in force on the ssDNA. After the first rip the bead movement was continued to increase the force on the ssDNA until a second smaller rupture of a ssDNA loop occurs at ∼60 seconds (Rip 2). **Figure 5B** depicts our interpretation of the positions of the dimers before and after Rip 1. Other events displaying rips upon applying tension to the ssDNA are shown in **Figure S22.**

**Figure 5.**
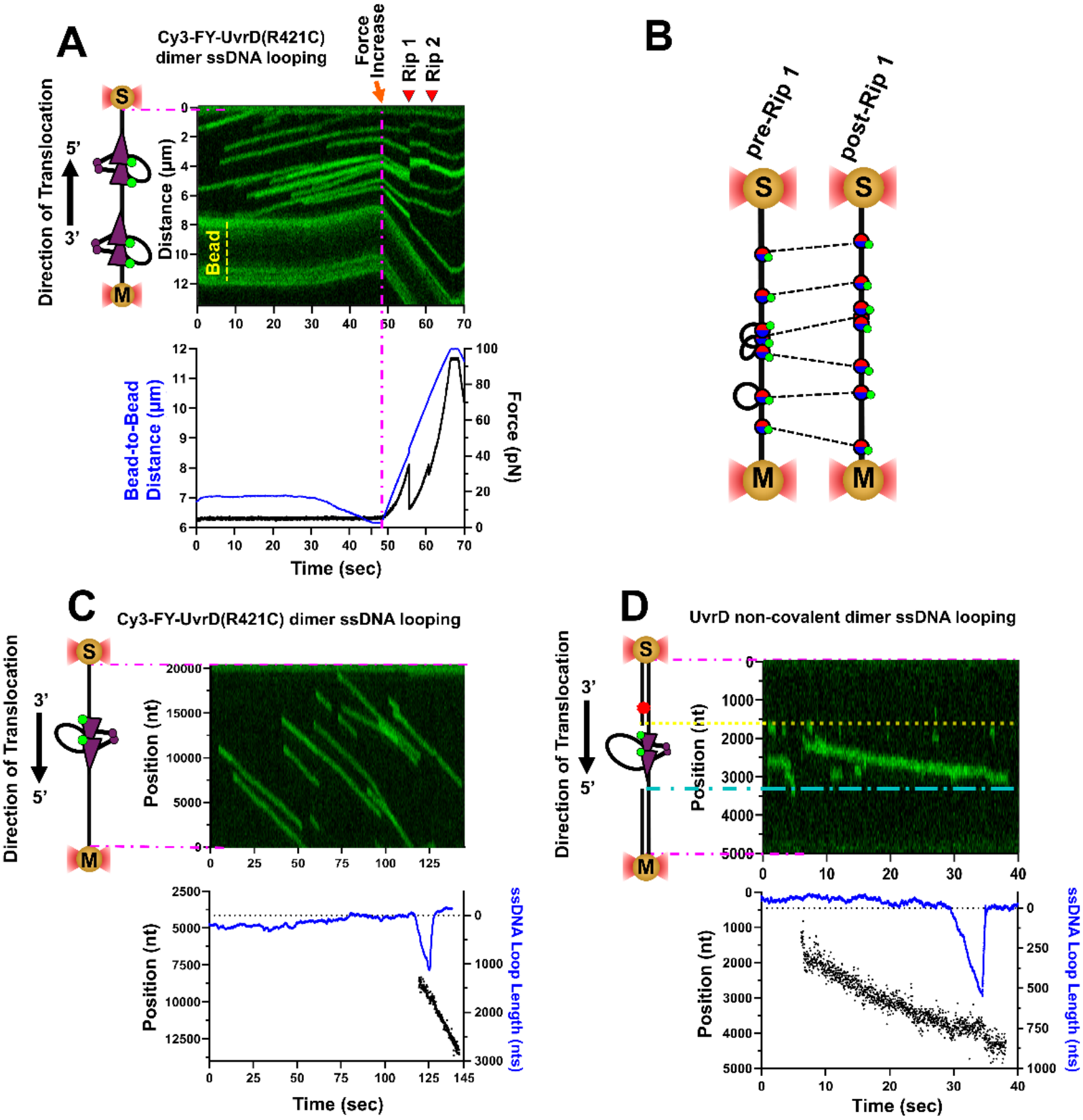
Covalent and non-covalent *E. coli* UvrD dimers also form ssDNA loops. **(A)** – Top panel – kymographs showing multiple Cy3-labeled crosslinked *E. coli* UvrD dimers (Cy3-FY-UvrD(R421C)) translocating 3’ to 5’ along the 20,452 nt ssDNA (held at 5 pN tension) toward the static bead, while forming ssDNA loops from internal sites on the ssDNA. At approximately 30 seconds, multiple internal ssDNA loops begin to form. Between 30-47 seconds, the mobile bead begins to move inward towards the static bead (blue curve), while the force remains constant (black line). At 47 seconds, the constant force feedback is removed causing the mobile bead to move outward at a constant rate, thus extending the ssDNA. The increased tension on the ssDNA causes a rupture in the ssDNA loops at ∼55 seconds (Rip 1), causing a transient decrease in force on the ssDNA. After the first rip the force on the ssDNA continues to increase until a second smaller rupture occurs at ∼60 seconds (Rip 2). **(B)**- schematic showing our interpretation of the positions of the dimers before and after Rip1. **(C)** – Top panel-kymograph of multiple Cy3-FY-UvrD(R421C) dimers translocating 3’ to 5’ away from the static bead along ssDNA held at a constant tension of 10 pN. The kymograph shows multiple Cy3-UvrD dimers translocating along the ssDNA until all but one dissociates. The remaining UvrD dimer then begins (at ∼120 sec) to form an almost 1,200 nt ssDNA loop before the loop is lost due to detachment of the leading subunit of the dimer based on scenario 4 in Figure 4F. **(D)** – Top panel-kymograph (green) showing one AF555 labeled non-covalent UvrD dimer translocating 3’ to 5’ along the ssDNA gap away from the static bead (dotted yellow line and dash-dot blue line show the ss/dsDNA junction positions). Lower panel- the same UvrD dimer begins to form an ∼ 500 nt long ssDNA loop at ∼28 seconds after which loop loss occurs resulting from detachment of the trailing subunit based on scenario 3 in Figure 4F.

The kymograph in **Figure 5C**, at a constant force of 10 pN, shows multiple Cy3-UvrD dimers translocating along the ssDNA until all but one dissociates. The kymograph for the remaining UvrD dimer (black line, lower panel) shows that it begins to form an almost 1,200 nt ssDNA loop before the loop is lost. Loop loss is due to detachment of the leading subunit of the dimer since the dimer position does not change relative to the stationary bead (scenario 4 in **Figure** 4F). Additional looping events by crosslinked UvrD dimers are shown in **Figure S23**. Non-covalent UvrD dimers also can form ssDNA loops while translocating. In **Figure 5D**, one AF555 labeled non-covalent UvrD dimer begins to form an ∼500 nt ssDNA loop at ∼30 seconds before loop loss occurs. The small jump forward by the dimer suggests that loop loss results from detachment of the trailing subunit (scenario 3 in **Figure 4F**). Additional looping events by non-crosslinked UvrD dimers are shown in **Figure S24**.

## Discussion

Unidirectional translocation of UvrD-family monomers has been studied extensively for PcrA(13, 14, 17) and UvrD(15, 16, 37–39), however monomers do not possess helicase activity by themselves due to auto-inhibition by the 2B sub-domain as shown directly for *E. coli* Rep(11, 12, 40) and *Mycobacterium* UvrD1(41). The active form of UvrD-family helicases is a homo-dimer(18, 19, 27, 28, 35) in the absence of accessory proteins(42–44) or force applied to the DNA(40, 45, 46). However, the ssDNA translocation properties of dimers have not been examined in detail. This is primarily due to the fact that non-covalent dimers, such as those formed by wild type UvrD, Rep and PcrA, exist in equilibrium with monomers, making it difficult to unambiguously differentiate monomer vs. dimer translocation. Recent structures of *Mtb* UvrD1 helicase identified the dimer interface between the two 2B sub-domains of each subunit, stabilized by a disulfide bond(25). This enabled us to place a Cys residue at that interface in the 2B sub-domains of UvrD and PcrA to generate and isolate covalent PcrA and UvrD dimers that possess constitutive helicase activity(25, 27, 28).

There are two general mechanisms by which a dimeric motor protein can move unidirectionally along ssDNA powered by ATP hydrolysis. One is a rolling or hand-over-hand mechanism in which the subunits alternate positions as the lead vs. trailing subunit(29), similar to the way in which dimeric kinesin moves along a microtubule(33) and for myosin-V dimer translocation along actin(34). The other is an inch-worm mechanism in which both subunits maintain their positions as the leading and trailing subunits(30, 35). Two sub-sets of an inch-worm mechanism can be considered. In a traditional inch-worm mechanism the two subunits alternately detach and rebind the DNA similar to a real inch-worm. In a sliding inch-worm mechanism, the two subunits maintain continuous contact with the DNA and each move by sliding along the DNA. Our data indicate a sliding inch-worm mechanism for UvrD-family dimer translocation during ssDNA looping (**Figure 6C**).

**Figure 6.**
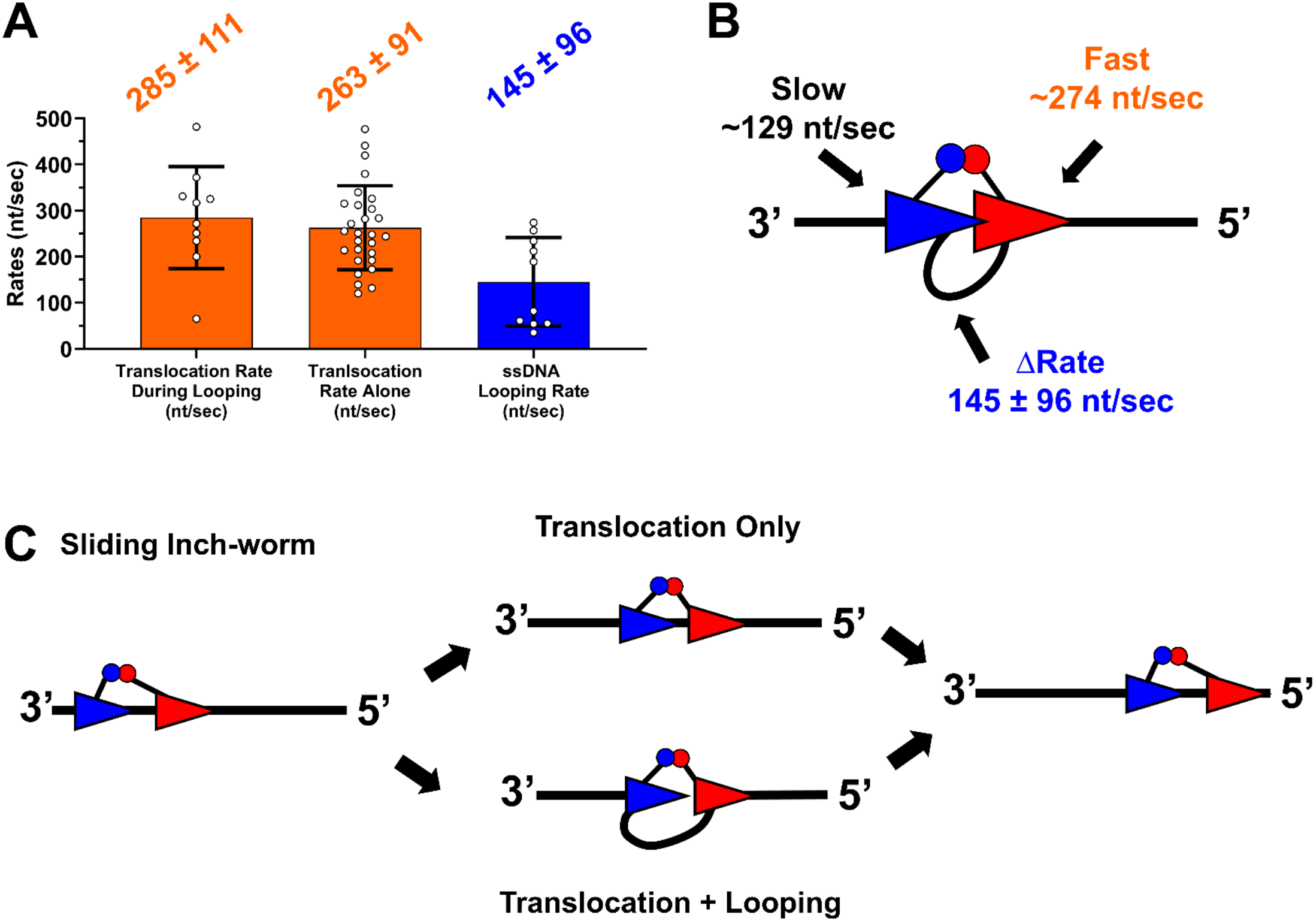
Sliding inch-worm model for dimer ssDNA translocation. **(A)** – ssDNA translocation rates of crosslinked PcrA(S425C) dimers while looping (285 ± 111 nt/sec) (**N = 10 events**) and in the absence of looping (263 ± 91 nt/sec) (**N = 28 events**) are the same, while the rate of formation of ssDNA loops is slower (145 ± 96 nt/sec) (**N = 10 events**). **(B)** – During ssDNA loop formation the average rate of ssDNA translocation by the lead subunit is faster (274 nt/sec) than the trailing subunit (129 nt/sec). **(C)** – Sliding inch-worm model for ssDNA translocation during DNA loop formation.

Our finding of ssDNA loop formation by dimers indicates that both subunits of the dimer must maintain continuous contact with the ssDNA during translocation while forming DNA loops. This observation precludes a hand-over-hand or an inch-worm mechanism in which the subunits transiently detach from the ssDNA. This leaves an inch-worm mechanism in which the same subunit remains as the leading subunit throughout the translocation cycle, but where both subunits maintain continuous contact with the ssDNA and slide along the ssDNA since detachment would result in loop loss. Finally, the rate of PcrA dimer translocation along ssDNA is essentially the same whether or not loops are being formed (**Figure 6A)**. However, in order for a ssDNA loop to form with these constraints, the lead subunit must translocate faster than the trailing subunit. In fact, the rate of ssDNA loop formation provides the relative difference in ssDNA translocation rates of the two subunits. The fact that we can simultaneously measure the rate of ssDNA translocation by a fluorescently labeled dimer (285 ±111 nt/sec) as well as the rate of ssDNA loop formation (145 ± 96 nt/sec) allows us to estimate the average translocation rates of the leading (285 ±111 nt/sec) and trailing (129 ± 207 nt/sec) subunits during loop formation (**Figure 6B**).

Our conclusion that the subunits of the PcrA and UvrD dimers translocate by sliding along the ssDNA is consistent with the fact that monomers of the UvrD-family translocases, PcrA (13, 14, 17), UvrD(15, 16, 37–39), Rep(11) and yeast Srs2(47), can slide unidirectionally along ssDNA. For PcrA and UvrD ssDNA translocation is tightly coupled to ATP hydrolysis with a coupling ratio of one ATP hydrolyzed per nucleotide translocated(16, 38). The large ssDNA looping events that we report here are only observed for dimers of PcrA and UvrD. Although looping of ssDNA by monomers of PcrA and UvrD has been observed(37, 48), the size of those ssDNA looping events are much smaller than the size of the dimer looping events we report here. Furthermore, looping by monomers was only observed when monomers were constrained at a 5’-ss/ds DNA junction(37, 48).

The frequency of loop formation that we observe is low in our experiments. However, the probability of ssDNA loop formation is strongly dependent on the force applied to the ssDNA with the frequency of looping increasing exponentially with decreasing force on the DNA(36). At zero force we estimate the frequency of ssDNA looping will be ∼32%. We view this as a minimum estimate since smaller loops are not likely to be detected in our experiments.

Our experiments do not provide information on the states of subunit binding to the ssDNA when ssDNA translocation occurs in the absence of DNA looping. It is possible that under these conditions both subunits move at the same rate or translocation occurs using only one subunit, or transient detachment of one subunit occurs during translocation, as in a rolling or traditional inch-worm mechanism, preventing stable loop formation. Unfortunately, we are also not able to assess whether DNA looping occurs during DNA unwinding since the inward movement of the bead position due to looping would oppose the outward movement of the bead position due to DNA unwinding. However, there is evidence for *E. coli* Rep that the lead subunit of the dimer is able to transiently detach from the DNA in order to interact with the DNA duplex during DNA unwinding(49).

There have been other reports of ssDNA looping by the human HelB enzyme, a Superfamily 1B 5’ to 3’ helicase/translocase(50). Although it was suggested that a HelB monomer is responsible for ssDNA loop formation, the oligomeric state of the HelB enzyme was not established in that study. We have removed this ambiguity since we observe ssDNA looping with crosslinked dimers, but not with monomers. It seems possible that ssDNA looping by HelB might also require a dimeric enzyme.

Finally, we observe a significant increase in the ssDNA translocation rates and processivities for crosslinked PcrA dimers vs. monomers at 10 pN. This increase in rate suggests that there is allosteric communication between the dimer subunits as suggested previously for PcrA (24) as well as UvrD and Rep(29, 35, 51). However, there is little difference in dimer vs. monomer translocation rates at 20 pN. In fact, our previous studies of crosslinked UvrD dimers(28) showed a ∼two-fold enhancement of ssDNA processivity but little difference in translocation rates relative to monomers at 10 pN. The fact that we also observe a lower frequency for ssDNA loop formation by UvrD dimers may indicate that PcrA dimers have a greater propensity than UvrD dimers to use both subunits of the dimer during translocation.

## Materials and Methods

### Buffers

Buffers were prepared with reagent grade chemicals using distilled water, further deionized with a Milli-Q purification system (Millipore Corp., Bedford, MA), and filtered through a 0.22 μm filter (Millipore, Cat. # MPGP002A1)**. Buffer Tx-y** is 10 mM Tris, pH 8.3 at 25°C (unless noted), where x denotes [NaCl] (Sigma-Aldrich, Cat. # S9888) and y denotes % (v/v) glycerol (ThermoScientific, Cat. # 032450.K7) (e.g., Buffer T20-20 contains 20 mM NaCl and 20% (v/v) glycerol). **Buffer Px-y** is 50 mM Tris (pH 8.3 at 25°C, unless noted) and 1 mM Na_2_-EDTA (Fisher, Cat. # S-311), where x denotes [NaCl] and y denotes % (v/v) glycerol. **Single Molecule Imaging Buffer** is Buffer T20-20 plus 1 mM MgCl_2_ (Sigma-Aldrich, Cat. # M0250), 500 µM ATP (Sigma-Aldrich, Cat. # A2383), 3 mM Trolox (Sigma-Aldrich, Cat. # 238813), 0.8% (w/v) D-glucose (Sigma-Aldrich, Cat. # G8270), Glucose Oxidase (Sigma-Aldrich, Cat. # G2133; 1 mg/mL (100 units/mL), final concentration) and Catalase (Sigma-Aldrich, Cat.# G2133; (0.4 mg/mL (590 units/mL), final concentration). **Labeling Buffer** is 50 mM KH_2_PO_4_/K_2_HPO_4_ (RPI, Cat. # P41200 & P41425) buffer pH 7.0, 20% v/v glycerol, 0.2 M NaCl. **PBS Buffer** (Corning, Cat. # 46-013-CM) is 137 mM NaCl, 2.7 mM KCl, 1.19 mM Phosphates, 500 µM EDTA and 5 mM NaN_3_. MgCl_2_ concentrations were determined by refractive index of a standard curve of stock solutions in water using a refractometer (Mark II Leica Inc., Buffalo, NY) at 20°C. Stock Trolox concentrations were determined by absorbance (A_290nm_) (ε_290_ = 2,350 M^−1^ cm^−1^). ATP stocks were prepared as described(52) (ε_259_ = 1.54×10^4^ M^−1^ cm^−1^).

### Protein expression plasmids

The plasmid expressing *B. stearothermophilus* PcrA mutant (S425C) was obtained from GENEWIZ (Azenta Life Sciences). For PcrA(S425C), a missense mutation was introduced into pET-22b-pcrA, an ampicillin resistant plasmid containing the wild-type PcrA gene, yielding a cysteine at position 425 of PcrA(S425C) to create pET-22b-pcrA(S425C) as described (27). The plasmid expressing FY-PcrA(S425C) protein was created by further modifying the pET-22b-pcrA(S425C) plasmid through the addition of a gBlock, purchased from IDT (Coralville, IA), containing an N-terminal tag that is positioned at the N-terminus of the expressed gene using a Gibson Assembly Master Mix Kit (New England Biolabs, Cat. # E2611S). The N-terminal tag consists of a leader sequence, a nona-His-tag (9x-His), a thrombin-tag, a SUMO-tag, a FLAG-tag, and ybbR-tag in that order (N to C). The leader sequence consists of amino acids Met-Val-Lys-Ile (N to C), which may aid in protein expression efficiency as described (53). The plasmid expressing the *E. coli* FY-UvrD(R421C) was created similarly, as the arginine to cysteine missense mutation at position 421 was introduced into plasmid pGG209ΔCys, a kanamycin resistant plasmid containing a modified WT *E. coli* UvrD gene in which all six naturally occurring cysteines were changed to serine (UvrDΔCys) as described(25, 27). The plasmid expressing the UvrD(R421C) mutant was then further modified to contain a tag at the N-terminus of the UvrD variant consisting of the same sequence as the N-terminal tag described above for FY-PcrA(S425C) (leader sequence, a 9x-His-tag, a thrombin-tag, a SUMO-tag, a FLAG-tag, and a ybbR-tag, in that order (N to C)). The SUMO tag increases solubility of the expressed protein and has a cleavage site that does not leave residual N-terminal tag residues before the FLAG tag of FY-PcrA(S425C) or FY-UvrD(R421C) after cleavage with ULP1 SUMO protease. The plasmid expressing the UvrDΔcys(A100C) protein was created through molecular cloning to transfer the UvrDΔcys gene, the UvrD gene that does not possess cysteine, from plasmid pGG209ΔCys into the expression vector pA10 as described (54). The UvrDΔcys gene in the pA10 expression vector possessed a hexa-histidine (6x-His) and thrombin cleavage site (MGSSHHHHHHSSGLVPRGSH, 20 aa) at the N-terminal end of the cysteine-less UvrD mutant to aid in purification and labeling. Site-directed mutagenesis was performed to introduce a missense mutation into position 100 of UvrDΔcys yielding a cysteine at position 100 for labeling with AF555 as described(54).

### Purification and fluorescent labeling proteins

Plasmid DNA encoding the FY-PcrA(S425C) with an N-terminal SUMO-tag was used to transform *E. coli* BL21(DE3) (Intact Genomics, Cat. # 1051-24), plated on LB agar plates (Lamda Biotech, Cat. # C121) with ampicillin (GoldBio, Cat. # A-301-25; 50 µg/mL), and left at 37°C overnight. The next morning, colonies were resuspended in Luria Broth (RPI, Cat. # L24340) and used to inoculate five fernbach flasks each containing 1 L of Luria Broth supplemented with ampicillin (25 µg/mL, final concentration). Cells were grown at 37°C while shaking (225 rpm) to an OD_600_ = 0.7-0.8 and protein expression was induced with 1 mM IPTG (GoldBio, Cat. # I2481C100) and grown overnight at 37°C. Cells were harvested by centrifugation (5,320 x g at 4°C), and resuspended in Buffer P100-0 (pH 7.9 at 22°C) followed by centrifugation (5,509 x g at 4°C). Cell pellets were kept at −80°C for storage before the next steps were completed.

Cell pellets were resuspended in Buffer P200-0 with 10% (w/v) sucrose, 1 mM PMSF (Sigma-Aldrich, Cat. # P7626), and 0.2 mg/mL lysozyme (Sigma-Aldrich, Cat. # L6876) and was left to incubate on ice for 20 minutes. Next, sodium deoxycholate (0.05% (w/v)) (Sigma-Aldrich, Cat. # D6750) was added to the cell lysate and incubated at 15°C for 20 minutes. NaCl was then added to 0.48 M, followed by incubation at 4°C for 20 minutes with stirring. Samples were sonicated on ice for 1 minute in 10 second intervals with 15 second off or rest periods between each interval. The sonicated cell lysate was cleared by centrifugation (25,000 x g at 4°C for 90 minutes). The supernatant was applied to a Nickel NTA Column (5 mL) (Marvelgent Biosciences, Cat.# 11-0224-100), in Buffer P250-20 (2 mL/min), washed with Buffer P250-20 and then Buffer P250-20 plus 15 mM imidazole (Acros, Cat.# 122020020) to remove non-specifically bound proteins. FY-PcrA(S425C) was eluted with Buffer P250-20 plus 500 mM imidazole. The eluate was collected, and ULP1 protease was added to the sample 125:1 (w/w) and dialyzed overnight against three changes of 1 L of Buffer P500-20. The dialyzed sample was diluted with Buffer P0-20 to a conductivity of 6-7.5mS/cm (75 mM NaCl) and applied to a Heparin Column (2 x 5 mL, Cytiva, Cat. # 17-0407-01). The column was washed with Buffer P75-20 and FY-PcrA(S425C) was eluted with a 60 mL NaCl gradient using Buffer P75-20 and Buffer P1000-20. The FY-PcrA(S425C) eluate was pooled and dialyzed against three changes of 1L Buffer P500-20. The sample was then diluted with Buffer P0-20 to a conductivity of ∼6-7.5 mS/cm (75 mM NaCl) and applied to a ssDNA column (∼36 mL), washed with Buffer P75-20 and eluted with an 80 mL NaCl gradient (75 mM to 2 M NaCl) using P75-20 and Buffer P2000-20. FY-PcrA(S425C) were pooled and dialyzed against three changes of Buffer P75-35 with 2 mM Na_2_-EDTA (1 L) and aliquots were flash frozen in liquid nitrogen and stored at −80°C.

The purification methods and materials for the other proteins used in these studies have already been described. Specifically FY-UvrD(R421C) was purified similarly to FY-PcrA(S425C) and purifications were performed as described (28). PcrA(S425C) was purified as described (27) and contains ∼80% crosslinked dimer. Lastly, the UvrDΔcys(A100C) was purified as described (54).

### Fluorescent labeling of proteins

Purified crosslinked FY-PcrA(S425C) protein samples were labeled with a Cy3 fluorophore as described (28) by mixing 21 mM MgCl_2_, 83 µM Cy3-CoA (Sirius Fine Chemicals, Bremen, Germany; Cat.# SC1143), 12 µM Sfp protein, and 700 nM FY-PcrA(S425C) (final concentrations) for 90 minutes on ice and then applying it to a Superdex 200 10/300 GL (GE, Cat.# 17-5175-01) size exclusion column equilibrated with 50 mM Tris (pH 8.3 at 25°C), 200 mM NaCl and 10% (v/v) glycerol. The eluate was monitored by absorbance at 280 nm and 552 nm to identify the fractions containing only crosslinked FY-PcrA(S425C) dimers which were pooled. Samples were flash frozen in liquid nitrogen and stored at −80°C. Cy3-FY-PcrA(S425C) dimer concentrations were determined by absorbance at 280 nm using **Eq.** (**1**), where (0.08 x A_552_) corrects for the contribution of Cy3 at 280 nm and ε_280_ is the extinction coefficient of FY-PcrA(S425C) dimers (ε_FY-PcrA(S425C),280nm_ = 1.55×10^5^ M^−1^ cm^−1^).

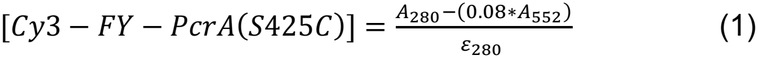

The Cy3 labeling efficiency of FY-PcrA(S425C) dimers was calculated using **Eq.** (**2**), where [U] is the concentration of Cy3-FY-PcrA(S425C) as calculated in **Eq.** (**1**), and ε_Cy3,552_ = 1.5×10^5^ M^−1^ cm^−1^.

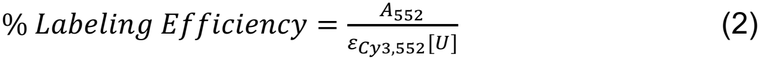

The labeling efficiency was 113 ± 40% (mean ± std, n = 2) per dimer (200% represents complete labeling of both subunits). As each FY-PcrA(S425C) dimer has two labeling sites, on average, 79% of dimers have at least one Cy3 fluorophore.

FY-UvrD(R421C) crosslinked dimers were labeled with Cy3 using the same methods as described (28). Briefly, crosslinked FY-UvrD(R421C) dimers were labeled with a Cy3 fluorophore by mixing 21 mM MgCl_2_, 55 µM Cy3-CoA, 9.2 µM Sfp protein, and 1.7 µM FY-UvrD (final concentrations) for 90 minutes on ice and then applying it to a Superdex 200 10/300 GL size exclusion column equilibrated with 50 mM Tris (pH 8.3 at 25°C), 1 M NaCl and 10% (v/v) glycerol. Cy3-FY-UvrD(R421C) dimer concentrations were determined by absorbance using extinction coefficient (ε_FY-UvrD(R421C),280nm_ = 2.14×10^5^ M^−1^ cm^−1^) and **Eq.** (**1**). The Cy3 labeling efficiency of FY-UvrD(R421C) dimers was calculated using **Eq.** (**2**), where [U] is the concentration of Cy3-FY-UvrD(R421C) as calculated in **Eq.** (**1**). The labeling efficiency was 154% per dimer (200% represents complete labeling of both subunits).

UvrDΔcys(A100C) was labeled with Alexa Fluor 555 C2 Maleimide (AF555) (Invitrogen, Cat. # A20346) in Labeling Buffer. TCEP (Tris(2-carboxyethyl)phosphine, Gold Bio, Cat. # TCEP25) freshly prepared (90 mM in Labeling Buffer), was added in excess to the protein solution (TCEP: Cysteine = 16), and was incubated at 4°C for 30 minutes. AF555 dye (prepared as a 20 mM stock in DMSO) was added to the protein solution in excess (dye: Cysteine ≥ 10) and mixed at 4°C overnight using a rotary mixer. The samples were protected from light during mixing. The labeled protein was separated from free dye using a size exclusion chromatography column consisting of 40 ml of Bio-Gel P-6 DG resin (90-180 µm) (BioRad, Cat. # 150-0738) in a 50 cm long column equilibrated with Labeling Buffer. Samples were flowed through the column by gravity and the labeled protein was separated from free dye during elution. The labeled protein was concentrated, and the labeling efficiency was determined to be 71%. Labeling efficiency was determined as described (28) using the extinction coefficients for the protein (ε_FY-UvrD(R421C),280nm_ = 2.14×10^5^ M^−1^ cm^−1^) and for the AF555 fluorophore label (ε_AF555,555_ = 1.55×10^5^ M^−1^ cm^−1^).

### ULP1 Protein

Purification of ULP1 SUMO protease was purified as described(55). DNA plasmid, pFGET19_Ulp1 (Addgene, Cat. # 64697), was used to recombinantly express a 6x-His tagged Ulp1 in BL21(DE3) cells (Intact Genomics, Cat. # 1051-24). ULP1 concentration was determined by absorbance (ε_280_ = 30,035 M^−1^ cm^−1^), aliquots were frozen in liquid nitrogen and stored at −80°C. Twenty-five milligrams of purified protein was obtained from 12.5 g of cell paste.

### Sfp Protein

Sfp protein was purified as described(56). Plasmid DNA, pET-Sfp (Addgene, Cat. # 159617)), was used to recombinantly express 6x-His tagged Sfp in BL21(DE3) cells. Protein concentrations were determined by absorbance (ε_280_ = 29,130 M^−1^ cm^−1^), and aliquots were frozen in liquid nitrogen and stored at −80°C. Thirty milligrams of purified protein was obtained from 5 g of cell paste using this protocol.

### Analytical Ultracentrifugation

Sedimentation velocity experiments were performed at 25°C at 42,000 rpm using a Proteome Lab XL-A Ultracentrifuge (Beckman Coulter, Indianapolis, IN) an An-50 Ti rotor and a double sector 12-mm Epon Charcoal-filled centerpiece. Cy3-FY-PcrA(S425C) and Cy3-FY-UvrD(R421C) samples (150-200 nM) were dialyzed vs. Buffer T20-20. Absorbance data were collected at 230 nm with two replicates each scan. Data were analyzed using SEDFIT to obtain sedimentation coefficient distributions, which were converted to s_20,w_ using SEDFIT (57). Partial specific volumes (*v̅*) for Cy3-FY-PcrA(S425C) at 25°C were calculated from the protein sequence using SEDFIT (*v̅* = 0.7394). Partial specific volumes were calculated in the same way for Cy3-FY-UvrD(R421C) at 25°C (*v̅* = 0.732) and samples of crosslinked UvrD contained 100% dimer as described (28). PcrA(S42C) samples in the absence of reducing agent contained ∼80% crosslinked dimer as described (27).

### Combined Optical Tweezer and Confocal Scanning

Single molecule DNA unwinding and translocation experiments were performed with a LUMICKS C-Trap controlled with Bluelake™ (v2.5) software. The combined optical tweezer and confocal scanning microscope (C-Trap) is outfitted with a μ-Flux™ Microfluidics System (LUMICKS) and a flow cell containing 5 channels (C1, LUMICKS). The flow cell was passivated before performing experiments by flowing PBS buffer (0.5 mL at 1.6 bar) through the syringes, lines, and flow cell, followed by 0.1% (w/v) BSA (Sigma, Cat.# A-6793) in PBS (0.5 mL at 1.6 bar).

The experimental outline is depicted in **Figure S1**. Streptavidin coated beads (4.38 μm, Spherotech Inc., Cat. # SVP-40-5) in channel 1 were captured in each of the two optical trapping lasers (1,064 nm). The beads were then moved to channel 2 under flow to trap DNA biotinylated on each end to form a ”dumbbell” configuration. The DNA is then moved to channel 3, which contains Single Molecule Imaging Buffer, and force was applied to create either the 5,005 nt gapped DNA or fully ssDNA (20,452 nt) as appropriate. DNA unwinding experiments used a 17,853 bp tether (LUMICKS, SKU00027) that contains two nicks on the same strand, enabling the formation of a 5,005 nt ssDNA gap flanked by dsDNA handles. The dsDNA handle that is unwound in the experiments is 6,396 bp in length, and the other dsDNA handle is 6,452 bp and contains an Atto 647N fluorophore on the translocating strand within the duplex DNA 177 bp away from the ssDNA gap. Translocation experiments used a 20,452 bp DNA (LUMICKS, SKU00014). The ssDNA gapped DNA was formed under flow (0.08-0.15 bar) while moving the mobile bead 8-9 μm away from the stationary bead. **Figure S1C** shows the change in force-extension curves upon creation of the gap.

Cumulative Distribution Function (CDF) plots of single-molecule data collected with the LUMICKS C-Trap **(Figures 2D & H, 3E, S4, S12, S16E, and S19)** were constructed and fit using either **Eq.** (**4**) or **Eq.** (**5**) to determine processivities. CDF plots were calculated using probabilities that the helicases will unwind, loop, or translocate by taking the binned number of observations, commonly called counts, divided by the total number of observations and integrating the data from shorter to longer lengths traveled. Probabilities are expressed as 1-CDF, to show that the probability that an enzyme will travel a specific length decreases for longer DNA lengths.

### Single Molecule Duplex DNA Unwinding

The 5,005 nt gapped DNA substrate was incubated in channel 4 containing Buffer T20-20 with 1 mM MgCl_2_, and ATP was used for PcrA(S425C) DNA unwinding studies. Experiments with Cy3-FY-PcrA(S425C) used Single Molecule Imaging Buffer, prepared by adding glucose oxidase and catalase to the buffer just before filtering the combined solution with a 0.22 µm filter (GenClone, Cat No. 25-243). After filtering, FY-PcrA(S425C) protein (3-5 nM) was added to the solution before loading into the microfluidics system. Kymographs acquired during unwinding experiments using Cy3-FY-PcrA(S425C) used a 532 nm (4% power) excitation laser, 12.2 ms line time, and a pixel size of 100 nm. The PcrA(S425C) protein samples contain ∼80% crosslinked dimer (∼20% monomer). The bead-to-bead distance in duplex DNA unwinding measurements were measured while implementing a force clamp (Kp (proportional gain), 10 nm/pN; Ki, (integral gain), 0.00 nm/pN; and Kd (derivative gain), 0.0 nm/pN x s; Force Feedback Frequency, 31.3Hz). The movement of the bead was converted to base pairs unwound by comparing the distance the mobile bead moved to the distance between the extensible Worm-Like Chain (eWLC) models of the initial tether and the fully unwound tether, as described (40, 46), using **Eq.** (**3**) (58), where k_B_ is the Boltzmann constant and T is absolute temperature (k_B_T = 4.11 pN(nm)).

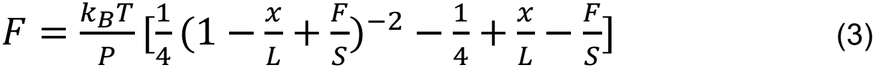

P is the persistence length, P_ds_ = 53 nm and P_ss_ = 1.2 nm. S is the stretch modulus, S_ds_ = 1,100 pN and S_ss_ = 1,000 pN. x is the length of the tether (nm). The contour length (L) of the DNA tether, was calculated by multiplying h by the number of base pairs or nucleotides, where h_ds_ = 0.34 nm/bp and h_ss_ = 0.59 nm/nt. ssDNA and dsDNA eWLC simulations were performed separately and summed to describe the properties of the DNA tether. The result of the simulations of the initial and unwound tether can be found in **Figure S1D**. Analysis was performed using Pylake (v1.6.1, LUMICKS) and Python scripts (v3.10.5) executed with Jupyter Notebooks

The average number of base pairs unwound per event, <N>, was obtained using **Eq.** (**4**), where N_1_ is the offset to adjust for the plateau seen at shorter distances, and N_2_, determined a fit of the cumulative distribution function of the fraction of unwinding events (1-CDF), Y, as a function of the duplex DNA unwound in base pairs, x.

### Single Molecule ssDNA translocation

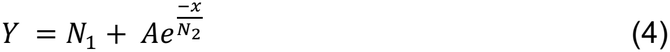

Single molecule translocation experiments were performed as described (59). The fully ssDNA (20,452 nt) was incubated in channel 4 containing Single Molecule Imaging Buffer, prepared as described for duplex DNA unwinding experiments. After filtering, FY-PcrA(S425C) protein (3-5 nM) was added to the solution before loading into the microfluidics system. Kymographs were acquired using a 532 nm laser at 4-6% power and a pixel size of 100 nm while the ssDNA was maintained at a constant tension of 10 or 20 pN. Constant tension was maintained on the DNA with a force-clamp using the same settings listed for the single molecule duplex DNA unwinding experiments. Individual molecule translocation trajectories were obtained by implementing the greedy tracking algorithm, which finds pixels with intensities above a threshold and subsequently refines an area of interest to determine a subpixel position before linking positions on the same trajectory together to follow the position of the molecule over time. To enable more robust tracking, the time along the kymograph image was binned by either two or four. Translocation distances and thus rates are measured relative to the stationary bead. Analysis was performed using Pylake (v1.6.1, LUMICKS) and Python scripts (v3.10.5) executed with Jupyter Notebooks. The average number of nucleotides translocated per binding event, <N>, was obtained by fitting the cumulative distribution function of the fraction of ssDNA translocation events, Y, as a function of translocation distance, x, to **Eq.** (**5**).

### Single Molecule ssDNA Looping

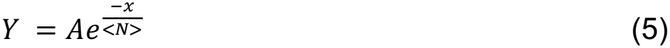

The 5,005 nt gapped DNA or fully ssDNA substrate (20,452 nt) was incubated in channel 4 containing Single Molecule Imaging Buffer, prepared as described for the duplex DNA unwinding experiments, using Cy3-FY-PcrA(S425C) (3-5 nM), Cy3-FY-UvrD(R421C) (1-5 nM), and AF55-UvrDΔcys(A100C) (0.5-2 nM). Kymographs were acquired with a 532 nm laser at 4-20% power and a pixel size of 100 nm. DNA looping experiments using PcrA(S425C) were performed by incubating the 5,005 nt ssDNA gapped DNA in channel 4 containing Buffer T20-20 with 1 mM MgCl_2_, and ATP. Individual single molecule translocation trajectories were tracked as described for ssDNA translocation. ssDNA looping was observed at constant tension maintained on the DNA with a force-clamp using the same settings listed for the single molecule duplex DNA unwinding experiments. Looping was observed at 5, 6, 10, and 20 pN and is indicated for each dataset. Similar to the analysis to determine the number of base pairs unwound above, determination of ssDNA loop lengths use **Eq.** (**3**) to calculate the end-to-end distance of a length of ssDNA used in experiments at a particular force. The length of a ssDNA, either the 5,005 nt or 20,452 nt ssDNA, was divided by the end-to-end distance of the tether to yield a conversion factor that calculates the length of the tether in nucleotides. The change in distance determines the length of the tether without the nucleotides in the ssDNA loop. In the case of the experiments using a 5,005 nt ssDNA at 10 pN **Eq.** (**3**) would yield a simulated bead-to-bead distance of 2.046 µm and a conversion factor of 2446 nt/µm (5,005 nt/2.046 µm) to convert the distance the mobile bead moved in the experiment to the length of the ssDNA looped in nucleotides. Analysis was performed using Pylake (v1.6.1, LUMICKS) and Python scripts (v3.10.5) executed with Jupyter Notebooks. The average ssDNA looping processivity, <N>, was obtained using **Eq.** (**4**), where N_1_ is the offset to adjust for the plateau seen at shorter distances, and N_2_, determined a fit of the cumulative distribution function of the fraction of ssDNA looping events (1-CDF), Y, as a function of the ssDNA looped in nucleotides, x.

## Data Materials and Software Availability

All data are included in the article and/or *SI Appendix*.

## Acknowledgements

This work was supported by NIH Grant R35 GM136632 (T.M.L). The LUMICKS C-Trap G2 was purchased with support from NIH Instrumentation grant S10OD030315. We thank Drs. Roberto Galletto, Eric Galburt, and Eric Tomko for fruitful discussions and insight.

## Author Contributions

K.N.M. and T.M.L designed research; K.N.M, B.N. and T.M.L. performed research; K.N.M, B.N. and T.M.L analyzed data; K.N.M. and T.M.L wrote the paper.

