## Supplemental Material for "DNA Looping Reveals a Sliding Inch-worm Mechanism for Dimeric UvrD-family Helicase Translocation"

e-mail: lohman@wustl.edu


Running title: DNA looping by dimeric SF1A helicases


Keywords: SF1A helicase dimer, Optical Tweezers, Fluorescence, DNA Motor Protein

**Table S1: Rate of duplex DNA unwinding, ssDNA looping, and ssDNA translocation by PcrA(S425C) and Cy3-FY-PcrA(S425C).**

| Activity | Construct | State | Tension (pN) | [ATP] µM | Rate |
|---|---|---|---|---|---|
| Unwinding | PcrA(S425C) | Dimer | 10 | 500 | 308 ± 115 bp/sec |
| Unwinding | PcrA(S425C) | Dimer | 10 | 50 | 184 ± 94 bp/sec |
| Looping | PcrA(S425C) | Dimer | 10 | 500 | 206 ± 71 nt/sec |
| Looping | PcrA(S425C) | Dimer | 10 | 50 | 174 ± 42 nt/sec |
| Looping | PcrA(S425C) | Dimer | 10 | 25 | 129 ± 37 nt/sec |
| Looping | PcrA(S425C) | Dimer | 10 | 10 | 46 ± 15 nt/sec |
| Looping | PcrA(S425C) | Dimer | 20 | 500 | 46 ± 14 nt/sec |
| Translocation | Cy3-FY-PcrA(S425C) | Dimer | 10 | 500 | 263 ± 91 nt/sec |
| Translocation | Cy3-FY-PcrA(S425C) | Dimer | 20 | 500 | 246 ± 120 nt/sec |
| Translocation | Cy3-FY-PcrA(S425C) | Monomer | 10 | 500 | 209 ± 109 nt/sec |
| Translocation | Cy3-FY-PcrA(S425C) | Monomer | 20 | 500 | 119 ± 74 nt/sec |
| Unwinding | Cy3-FY-PcrA(S425C) | Dimer | 10 | 500 | 284 ± 99 bp/sec |
| Looping | Cy3-FY-PcrA(S425C) | Dimer | 10 | 500 | 145 ± 96 nt/sec |
| Translocation while looping | Cy3-FY-PcrA(S425C | Dimer | 10 | 500 | 285 ± 111 nt/sec |

**Table S2: Processivity of duplex DNA unwinding, ssDNA looping, and ssDNA translocation by PcrA(S425C) and Cy3-FY-PcrA(S425C).**

| Activity | Construct | Form | Tension (pN) | [ATP] µM | $\langle N \rangle$ = average bp or nt traveled |
|---|---|---|---|---|---|
| Unwinding | PcrA(S425C) | Dimer | 10 | 500 | 678 ± 20 bp |
| Unwinding | PcrA(S425C) | Dimer | 10 | 50 | 404 ± 15 bp |
| Looping | PcrA(S425C) | Dimer | 10 | 500 | 291 ± 8 nt |
| Looping | PcrA(S425C) | Dimer | 10 | 50 | 217 ± 12 nt |
| Looping | PcrA(S425C) | Dimer | 10 | 25 | 213 ± 17 nt |
| Looping | PcrA(S425C) | Dimer | 20 | 500 | 181 ± 3 nt |
| Translocation | Cy3-FY-PcrA(S425C) | Dimer | 10 | 500 | 2966 ± 60 nt |
| Translocation | Cy3-FY-PcrA(S425C) | Dimer | 20 | 500 | 3552 ± 93 nt |
| Translocation | Cy3-FY-PcrA(S425C) | Monomer | 10 | 500 | 483 ± 18 nt |
| Translocation | Cy3-FY-PcrA(S425C) | Monomer | 20 | 500 | 948 ± 46 nt |
| Unwinding | Cy3-FY-PcrA(S425C) | Dimer | 10 | 500 | 622 ± 52 bp |

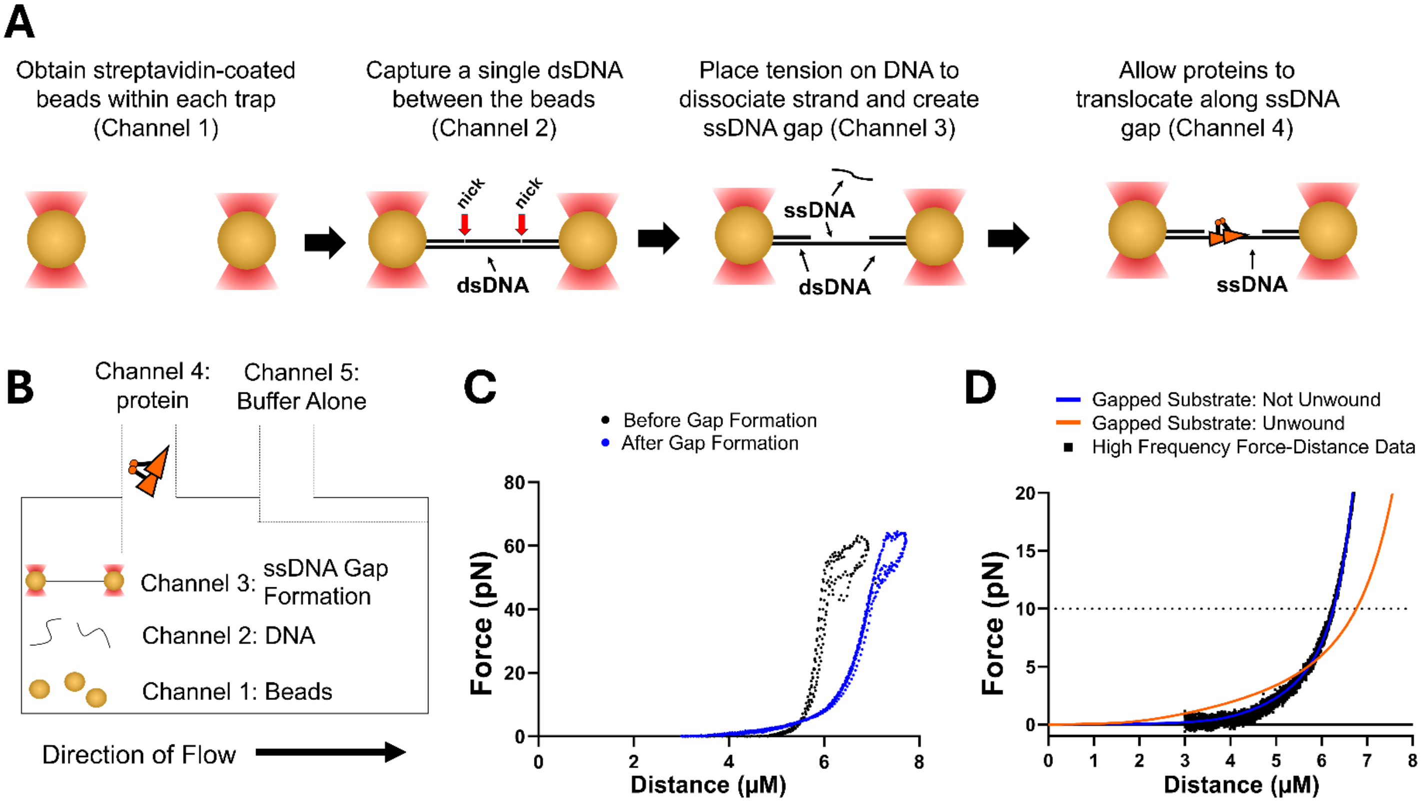


**Figure S1. Single-molecule LUMICKS C-Trap experimental set-up. (A)** Work-flow to create a 5,005 nt ssDNA gap in a single DNA molecule begins in Channel 1 by obtaining a single streptavidin-coated polystyrene bead within each trap (see panel B). The trapped beads are moved into Channel 2 to capture a single dsDNA molecule between the beads. The dsDNA tether is moved into Channel 3 where tension is placed on the DNA until the complementary strand of DNA dissociates, producing a 5,005 nt ssDNA gap. The 5,005 nt gapped DNA is then moved into Channel 4 for experiments. **(B)** Schematic of the LUMICKS flow cell used in the optical tweezers experiments. Channel 1 contains polystyrene beads (4.38 µm diameter) coated with streptavidin, while Channel 2 contains biotinylated dsDNA (17,853 bp with two nicks or 20,452 bp). In Channel 2 or 3 force is applied to the dsDNA to form a 5,005 nt gapped DNA or fully ssDNA. Channel 4 contains 1-5 nM protein. **(C)** Force-extension profiles of the (Black)- doubly nicked dsDNA used in Figures 2 and 5; (Blue)- after formation of the 5,005 nt gapped DNA. **(D)** Simulated force-extension curves for the 5,005 nt gapped DNA used in the DNA unwinding experiments in Figures 2 and 5. Blue curve is a simulation for the DNA consisting of 5,005 nt of ssDNA and 12,848 bp of dsDNA (summation of both DNA handles) before DNA unwinding (simulated using **Eq. (3)**). Orange curve is the simulation for the fully unwound tether with 11,401 nt of ssDNA and one dsDNA handle of 6,452 bp. Black squares are data collected while extending the gapped DNA substrate and was down sampled to 200 Hz from 78,125 Hz by decimation. Data were collected in Single-Molecule Imaging Buffer in the absence of protein. The tether was extended twice before returning to the initial distance of 3 µm.

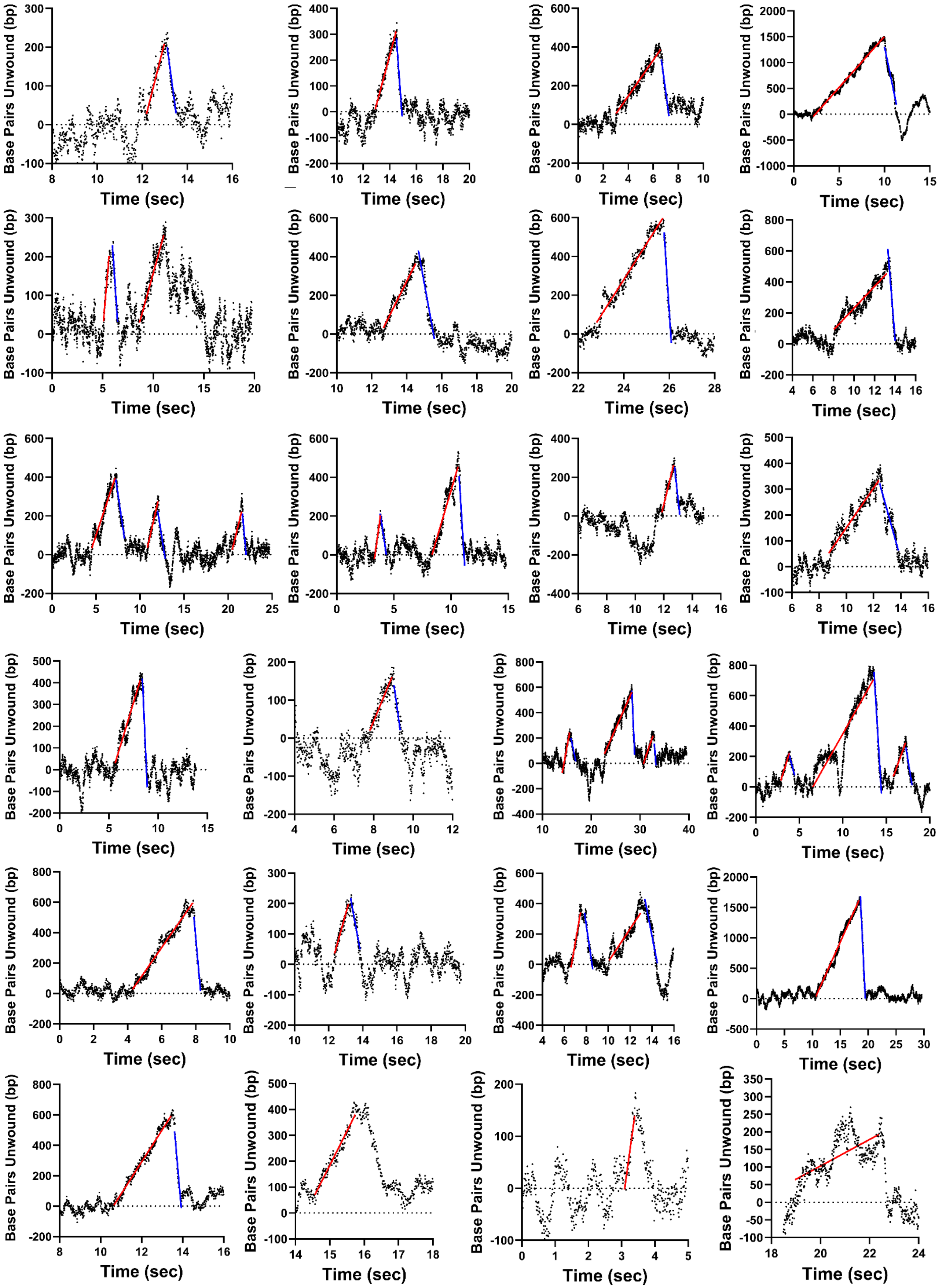

Base Pairs Unwound (bp)
300 200 100 0 -100
8 10 12 14 16
Time (sec)
Base Pairs Unwound (bp)
400 300 200 100 0 -100 -200
10 12 14 16 18 20
Time (sec)
Base Pairs Unwound (bp)
600 400 200 0 -200
0 2 4 6 8 10
Time (sec)
Base Pairs Unwound (bp)
2000 1500 1000 500 0 -500 -1000
0 5 10 15
Time (sec)
Base Pairs Unwound (bp)
300 200 100 0 -100
0 5 10 15 20
Time (sec)
Base Pairs Unwound (bp)
600 400 200 0 -200
10 12 14 16 18 20
Time (sec)
Base Pairs Unwound (bp)
600 400 200 0 -200
22 24 26 28
Time (sec)
Base Pairs Unwound (bp)
800 600 400 200 0 -200
4 6 8 10 12 14 16
Time (sec)
Base Pairs Unwound (bp)
600 400 200 0 -200
0 5 10 15 20 25
Time (sec)
Base Pairs Unwound (bp)
600 400 200 0 -200
0 5 10 15
Time (sec)
Base Pairs Unwound (bp)
400 200 0 -200 -400
6 8 10 12 14 16
Time (sec)
Base Pairs Unwound (bp)
500 400 300 200 100 0 -100
6 8 10 12 14 16
Time (sec)
Base Pairs Unwound (bp)
500 400 300 200 100 0 -100 -200
0 5 10 15
Time (sec)
Base Pairs Unwound (bp)
200 100 0 -100 -200
4 6 8 10 12
Time (sec)
Base Pairs Unwound (bp)
800 600 400 200 0 -200 -400
10 20 30 40
Time (sec)
Base Pairs Unwound (bp)
800 600 400 200 0 -200
0 5 10 15 20
Time (sec)
Base Pairs Unwound (bp)
800 600 400 200 0 -200
0 2 4 6 8 10
Time (sec)
Base Pairs Unwound (bp)
300 200 100 0 -100 -200
10 12 14 16 18 20
Time (sec)
Base Pairs Unwound (bp)
600 400 200 0 -200 -400
4 6 8 10 12 14 16
Time (sec)
Base Pairs Unwound (bp)
2000 1500 1000 500 0 -500
0 5 10 15 20 25 30
Time (sec)
Base Pairs Unwound (bp)
800 600 400 200 0 -200
8 10 12 14 16
Time (sec)
Base Pairs Unwound (bp)
500 400 300 200 100 0 -100
14 15 16 17 18
Time (sec)
Base Pairs Unwound (bp)
200 100 0 -100
0 1 2 3 4 5
Time (sec)
Base Pairs Unwound (bp)
350 300 250 200 150 100 50 0 -50 -100
18 20 22 24
Time (sec)

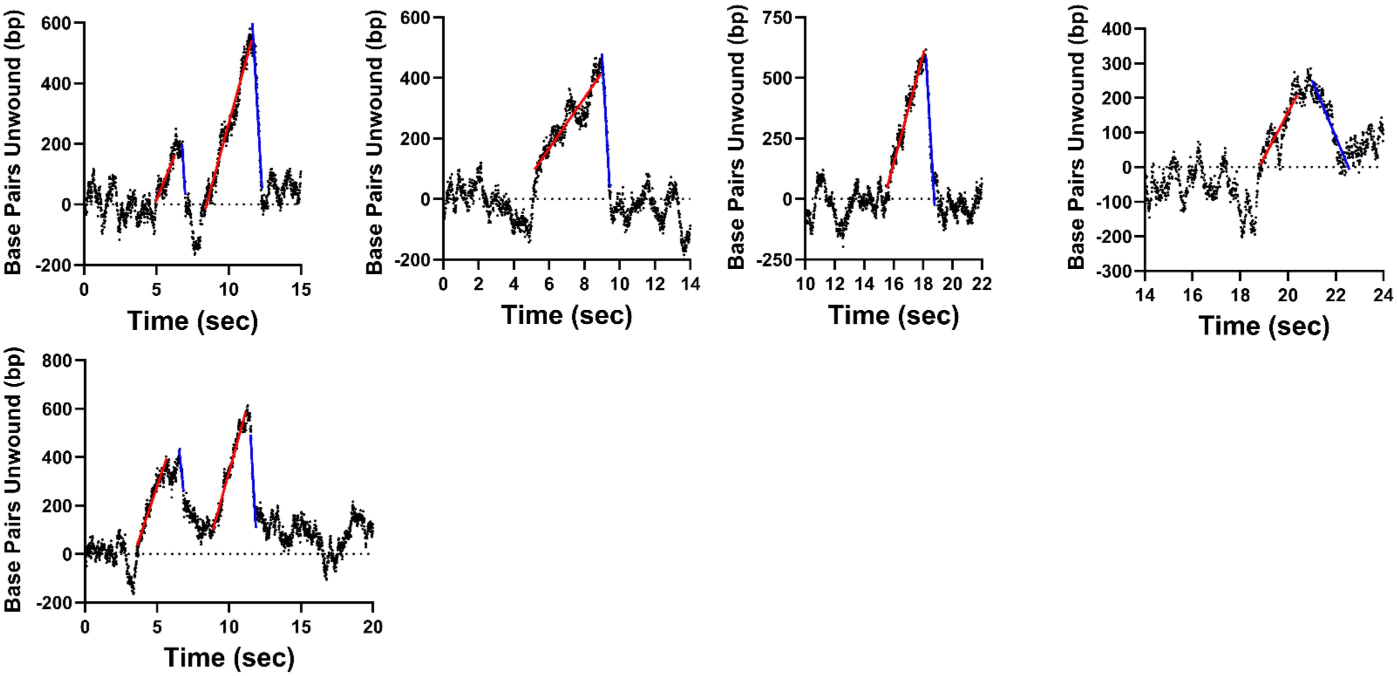


**Figure S2. Individual DNA unwinding events for PcrA(S425C) dimers at 50 µM ATP associated with the data in Figure 2C, S4, and S5.** Each DNA unwinding event was obtained in Buffer T20-20, 50 µM ATP, 1 mM $MgCl_2$ at 10 pN of tension and 25°C. Red lines show the linear fits to DNA unwinding events and blue lines show linear fits to the rehybridization events.

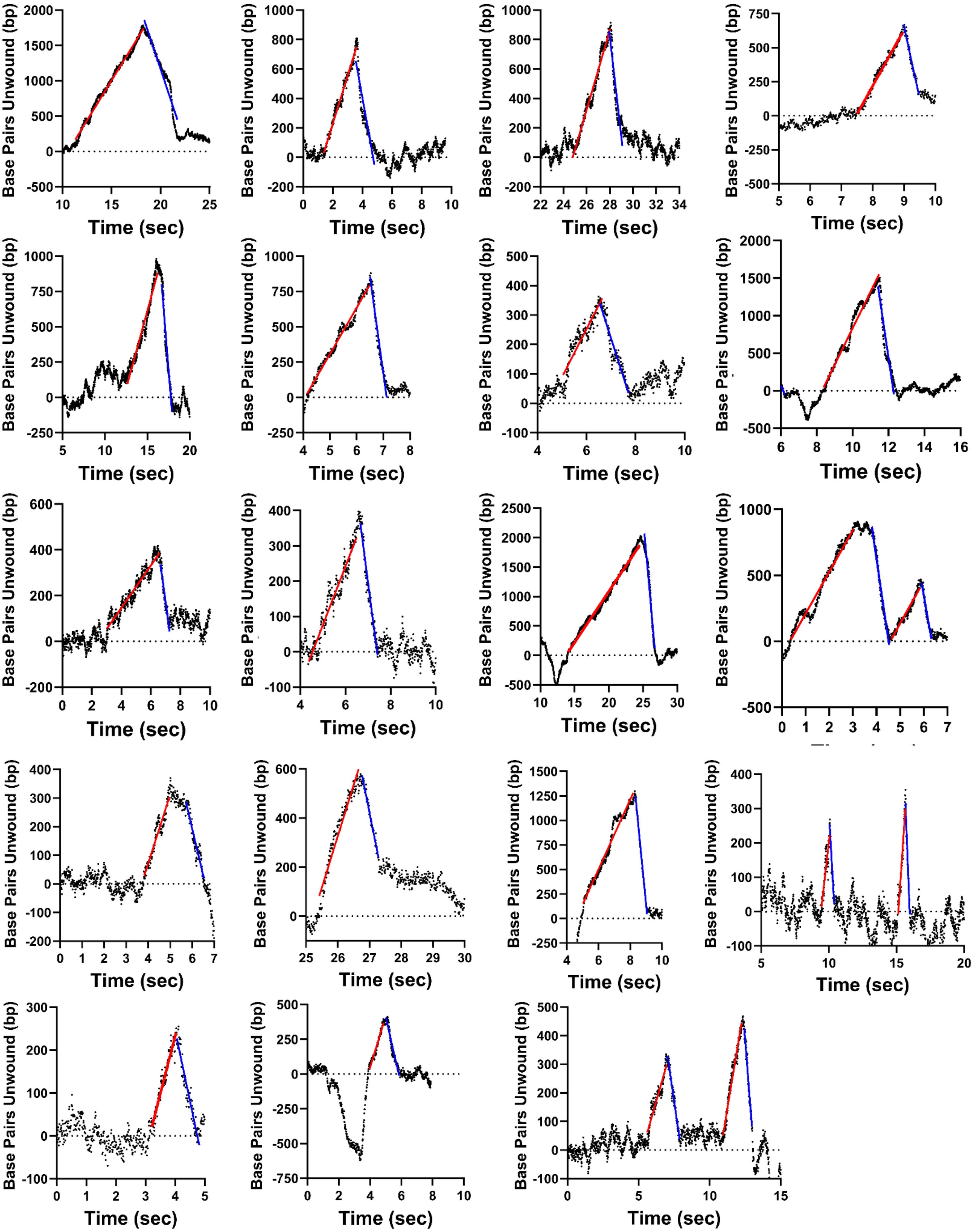

Base Pairs Unwound (bp)
2000 1500 1000 500 0 -500
10 15 20 25
Time (sec)
Base Pairs Unwound (bp)
1000 800 600 400 200 0 -200
0 2 4 6 8 10
Time (sec)
Base Pairs Unwound (bp)
1000 800 600 400 200 0 -200
22 24 26 28 30 32 34
Time (sec)
Base Pairs Unwound (bp)
750 500 250 0 -250 -500
5 6 7 8 9 10
Time (sec)
Base Pairs Unwound (bp)
1000 750 500 250 0 -250
5 10 15 20
Time (sec)
Base Pairs Unwound (bp)
1000 750 500 250 0 -250
4 5 6 7 8
Time (sec)
Base Pairs Unwound (bp)
500 400 300 200 100 0 -100
4 6 8 10
Time (sec)
Base Pairs Unwound (bp)
2000 1500 1000 500 0 -500
6 8 10 12 14 16
Time (sec)
Base Pairs Unwound (bp)
600 400 200 0 -200
0 2 4 6 8 10
Time (sec)
Base Pairs Unwound (bp)
400 300 200 100 0 -100
4 6 8 10
Time (sec)
Base Pairs Unwound (bp)
2500 2000 1500 1000 500 0 -500
10 15 20 25 30
Time (sec)
Base Pairs Unwound (bp)
1000 500 0 -500
0 1 2 3 4 5 6 7
Base Pairs Unwound (bp)
400 300 200 100 0 -100 -200
0 1 2 3 4 5 6 7
Time (sec)
Base Pairs Unwound (bp)
600 400 200 0
25 26 27 28 29 30
Time (sec)
Base Pairs Unwound (bp)
1500 1250 1000 750 500 250 0 -250
4 6 8 10
Time (sec)
Base Pairs Unwound (bp)
400 300 200 100 0 -100
5 10 15 20
Time (sec)
Base Pairs Unwound (bp)
300 200 100 0 -100
0 1 2 3 4 5
Time (sec)
Base Pairs Unwound (bp)
500 250 0 -250 -500 -750
0 2 4 6 8 10
Time (sec)
Base Pairs Unwound (bp)
500 400 300 200 100 0 -100
0 5 10 15
Time (sec)

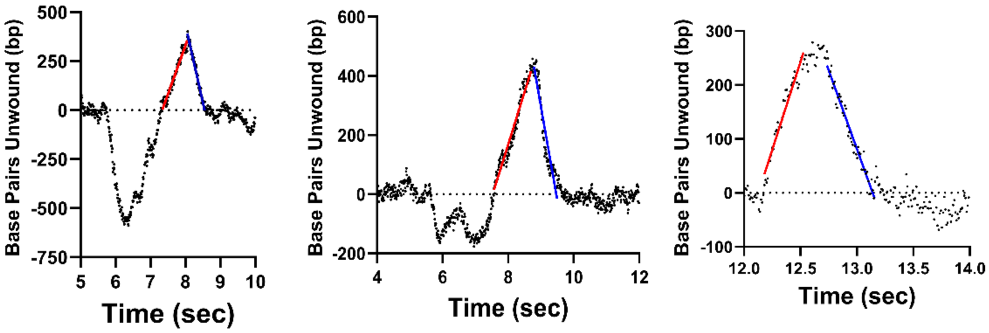


**Figure S3. Individual DNA unwinding events for PcrA(S425C) dimers at 500 µM ATP in Figure 2C, 2D, and S5.** Each DNA unwinding event was obtained in Buffer T20-20, 500 µM ATP, 1 mM $MgCl_2$ at 10 pN of tension and 25°C. Red lines show the linear fits to DNA unwinding events and blue lines show linear fits to the rehybridization events.

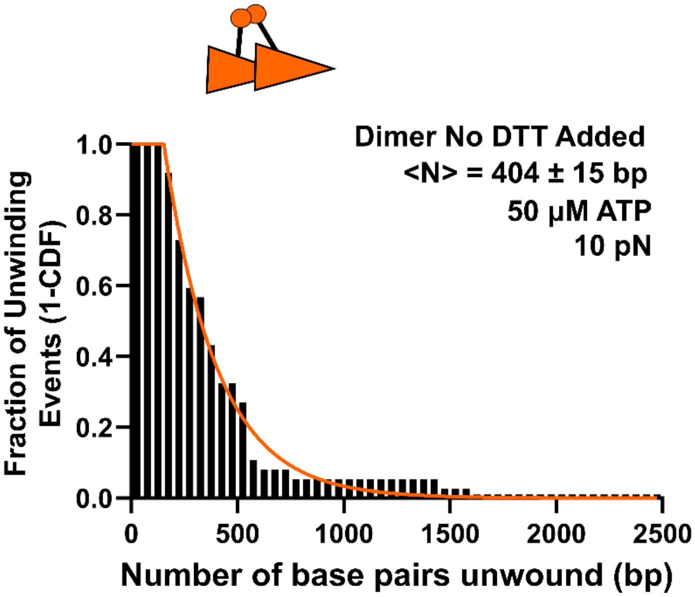


**Figure S4. Processivity of duplex DNA unwinding by PcrA(S425C) on gapped DNA under 10 pN of tension.** Duplex DNA unwinding was monitored on the gapped DNA tether depicted in Figure 2A in Buffer T20-20, 50 µM ATP, 1 mM $MgCl_2$ at 10pN for PcrA(S425C) crosslinked dimers. Plot of the fraction of unwinding events for dimers (1-CDF) as a function of duplex DNA unwound in base pairs (bp) (n = 40 events). Data were fit with a plateau followed by a single exponential decay **(Eq. (4))**, yielding the average number of nucleotides translocated $<N>$ ($N_1+N_2=<N>$).

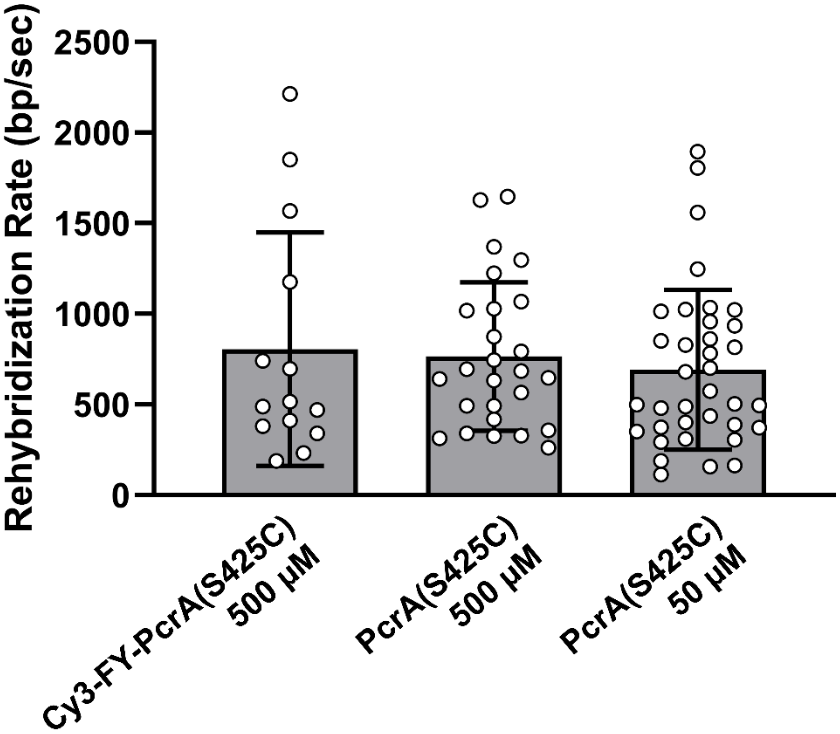


**Figure S5. Rates of double-stranded DNA rehybridization.** Rates of DNA rehybridization were determined by fitting the data in Figures S2, S3, & S17 (blue linear lines). DNA rehybridization rates are 805 ± 643 bp/sec for Cy3-FY-PcrA(S425C) dimers (n = 14 events) collected in Single-Molecule Imaging Buffer (500 µM ATP) at 25°C, 765 ± 409 bp/sec for PcrA(S425C) dimers (n = 26 events) in 500 µM ATP and 692 ± 441 bp/sec for PcrA(S425C) dimers (n = 36 events) in 50 µM ATP in Buffer T20-20 and 1 mM $MgCl_2$ at 25°C.

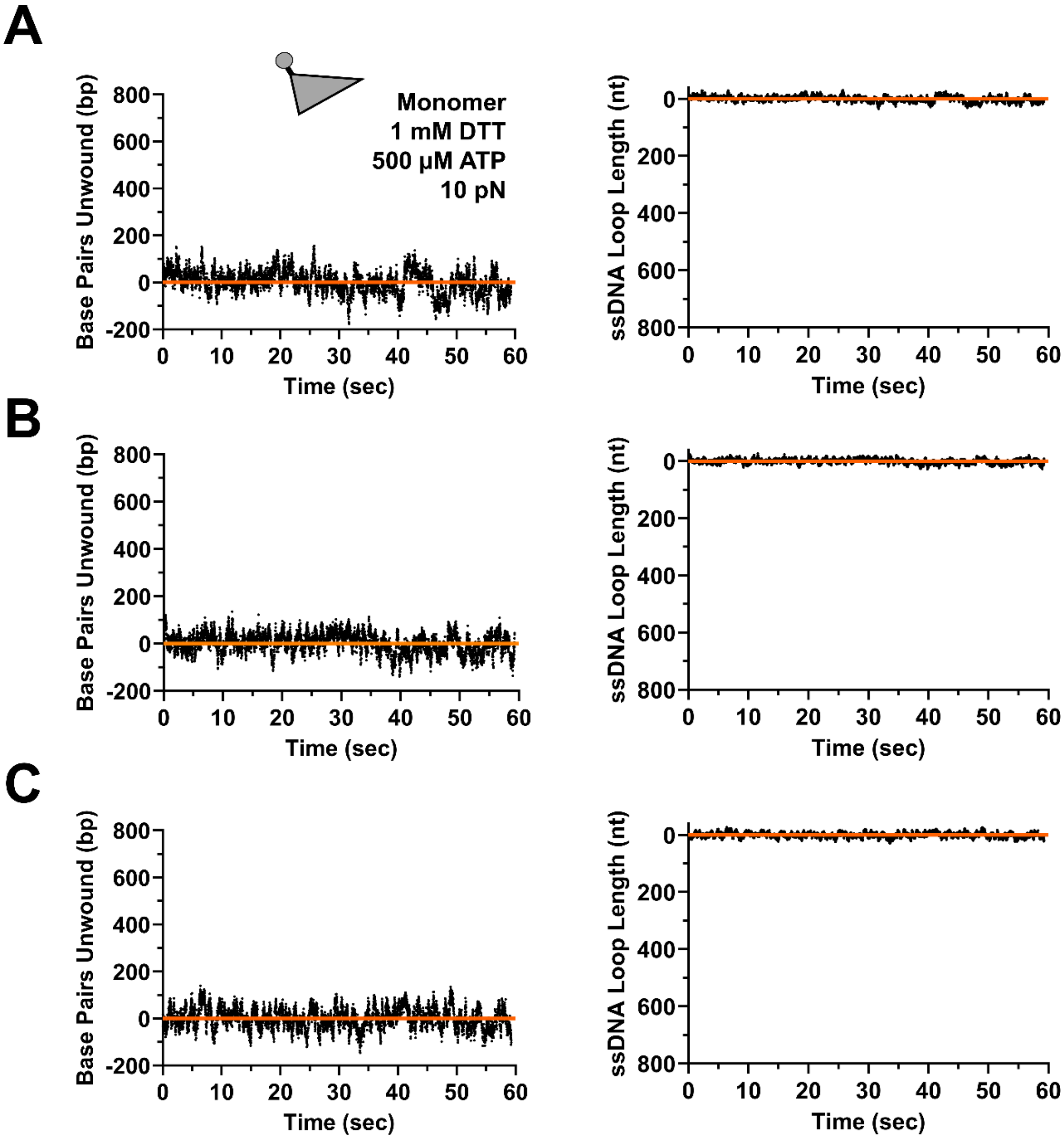


**Figure S6. DNA unwinding and looping analysis showing PcrA(S425C) monomers cannot unwind duplex DNA or loop ssDNA.** The absence of duplex DNA unwinding (left) and ssDNA looping (right) was monitored on the 5,005 nt gapped DNA depicted in Figure 2A in Buffer T20-20, 500 μM ATP, 1 mM $MgCl_2$, and 1 mM DTT at 10 pN and 25°C in the presence of 3 nM PcrA(S425C) monomers. **(A-C)** Plots of the representative data collected of the absence of DNA unwinding on the left and that data analyzed on the right displaying the absence of ssDNA looping events. The orange line within each plot follows the zero base pairs unwound (left) or zero nucleotides of ssDNA looped (right) for each minute the tether was observed.

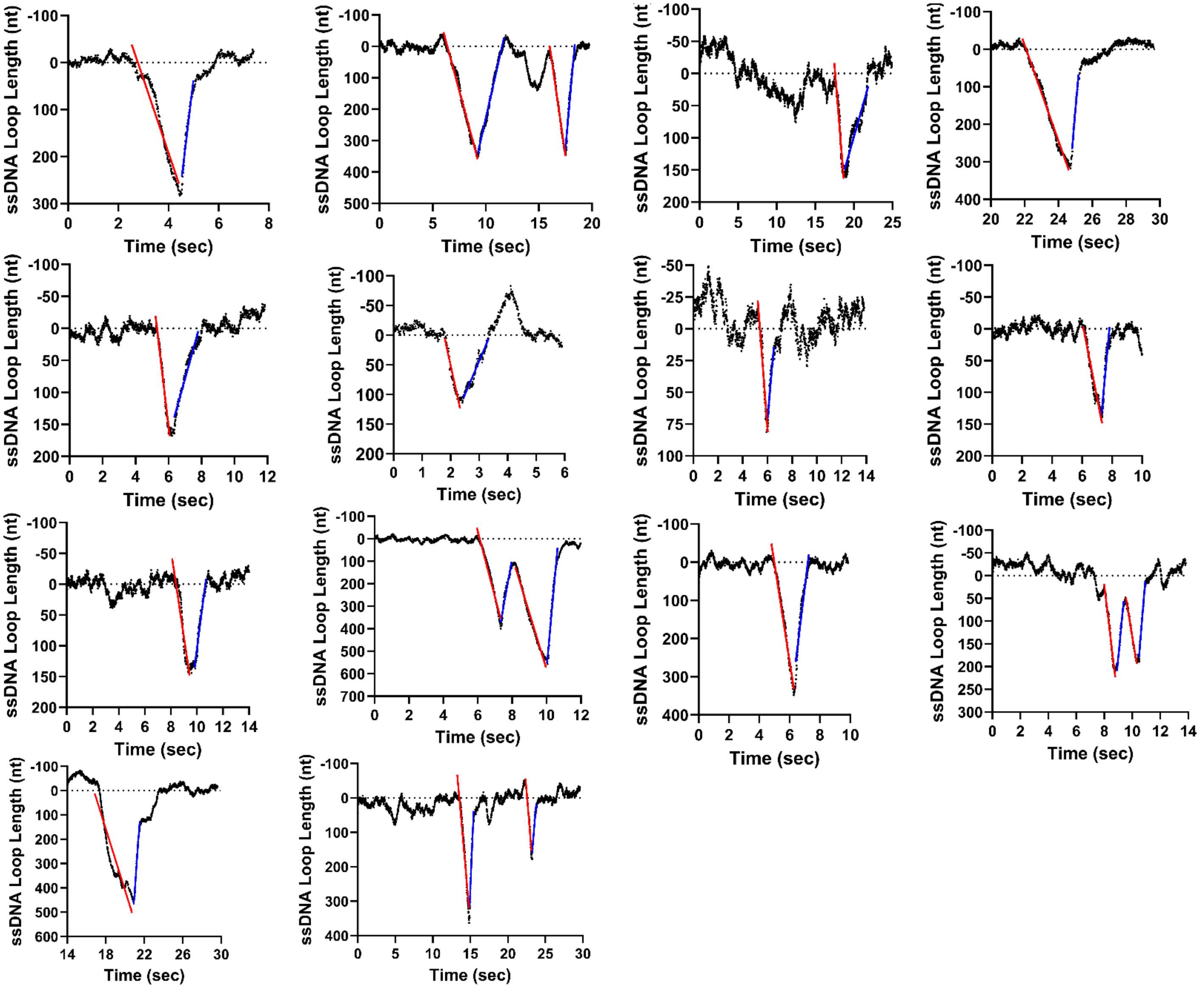


**Figure S7. Individual ssDNA looping events for PcrA(S425C) dimers at 500 μM ATP in Figure 2G, 2H, and S14.** Each ssDNA looping event was obtained in Buffer T20-20, 500 μM ATP, 1 mM $MgCl_2$ at 10 pN of tension and 25°C. Red lines show the linear fits to ssDNA looping events and blue lines show linear fits to the ssDNA loop loss events.

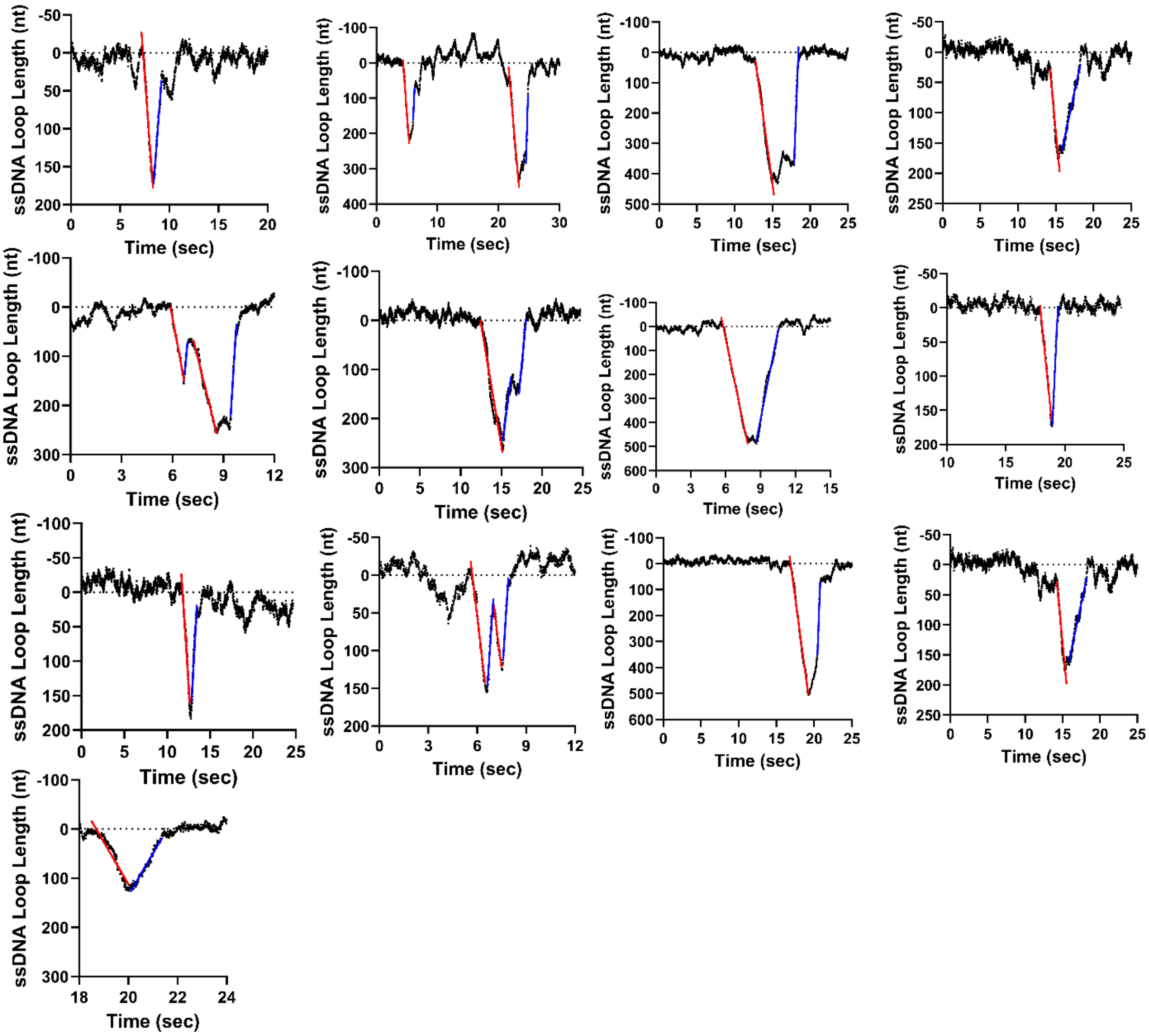


**Figure S8. Individual ssDNA looping events for PcrA(S425C) dimers at 50 µM ATP in Figure 2G, S12A, and S14.** Each ssDNA looping event was obtained in Buffer T20-20, 50 µM ATP, 1 mM $MgCl_2$ at 10 pN of tension and 25°C. Red lines show the linear fits to ssDNA looping events and blue lines show linear fits to the ssDNA loop loss events.

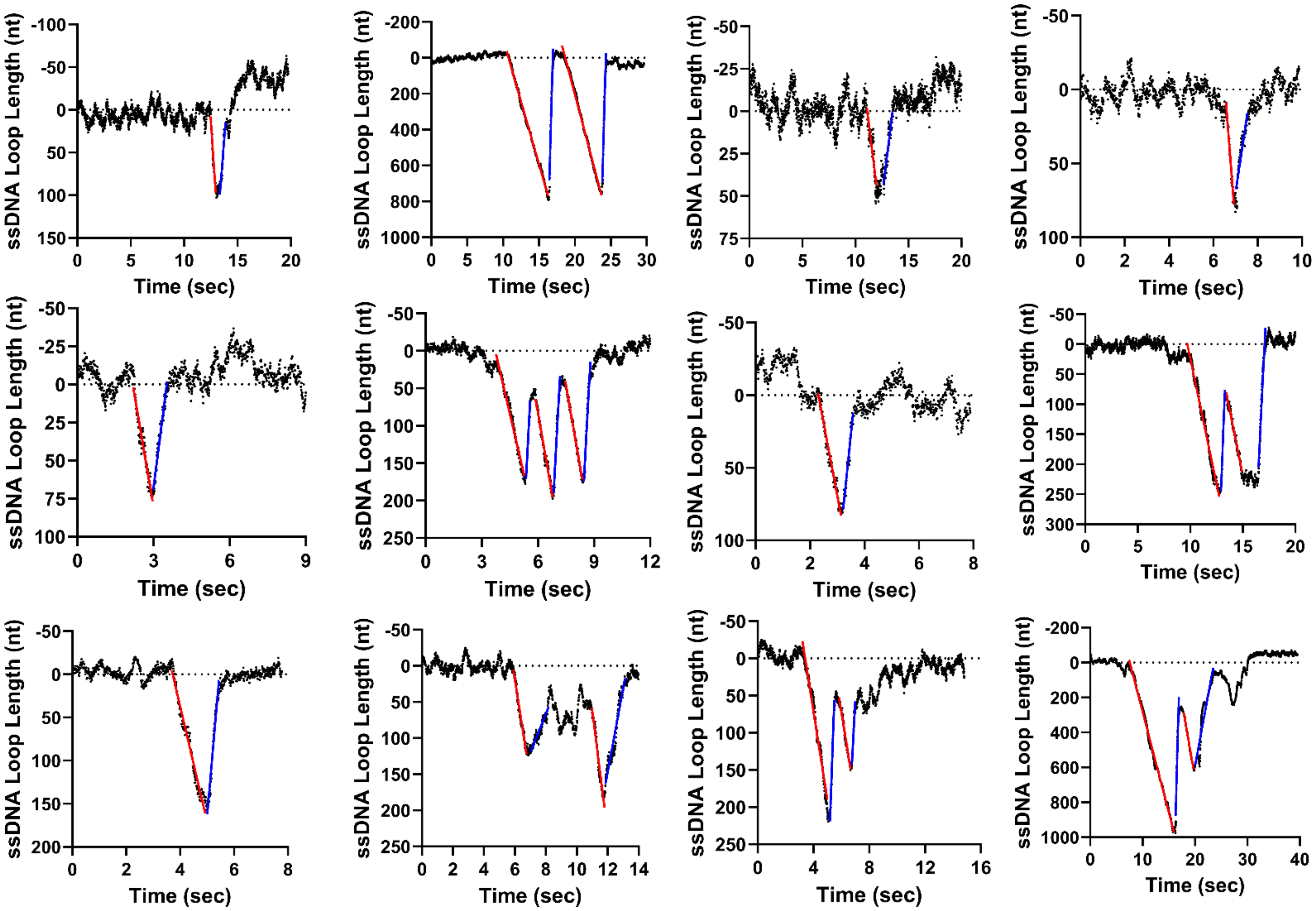


**Figure S9. Individual ssDNA looping events for PcrA(S425C) dimers at 25 µM ATP in Figure 2G, S12B, and S14.** Each ssDNA looping event was obtained in Buffer T20-20, 25 µM ATP, 1 mM $MgCl_2$ at 10 pN of tension and 25°C. Red lines show the linear fits to ssDNA looping events and blue lines show linear fits to the ssDNA loop loss events.

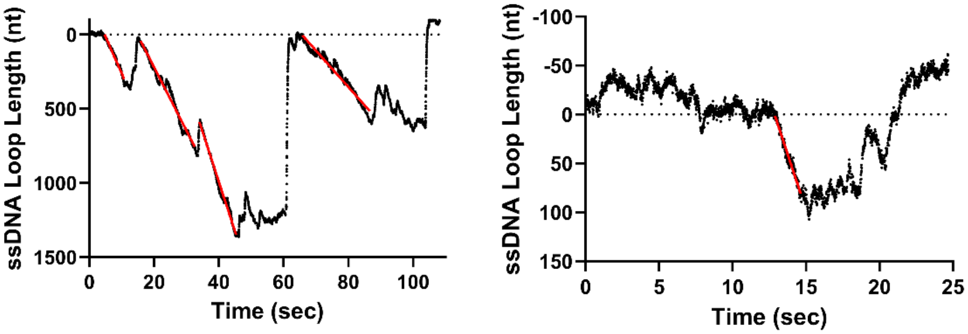


**Figure S10. Individual ssDNA looping events for PcrA(S425C) dimers at 10 µM ATP in Figure 2G.** Each ssDNA looping event was obtained in Buffer T20-20, 10 µM ATP, 1 mM $MgCl_2$ at 10 pN of tension and 25°C. Red lines show the linear fits to ssDNA looping events.

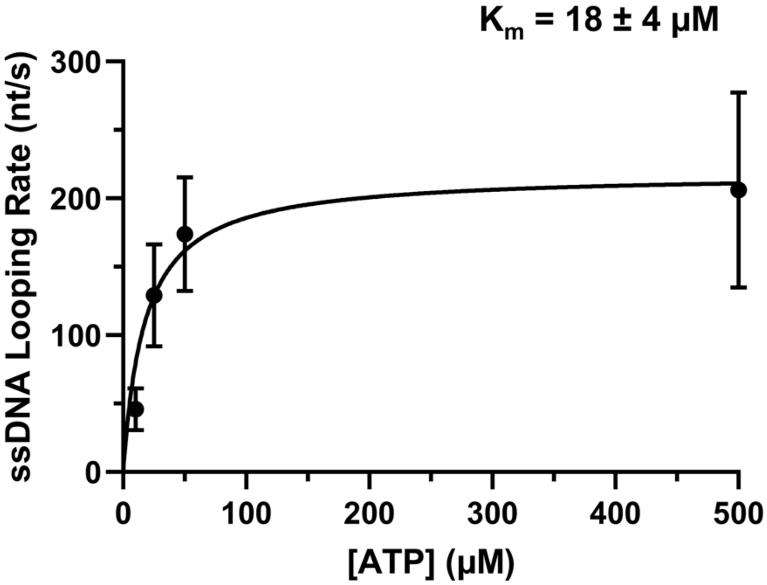


**Figure S11. Michalis-Menten constant determination of ssDNA looping by PcrA(S425C) dimers under 10 pN of tension.** Michalis-Menten fit of ssDNA looping rates shown in Figure 2G versus [ATP]. ssDNA looping events were obtained in Buffer T20-20, 1 mM $MgCl_2$ at 10 pN of tension and 25°C. Measurements were taken with varied [ATP] using the 5,005 nt gapped DNA depicted in Figure 2A & E. The $K_m$ determined from the fit is 18 ± 4 µM.

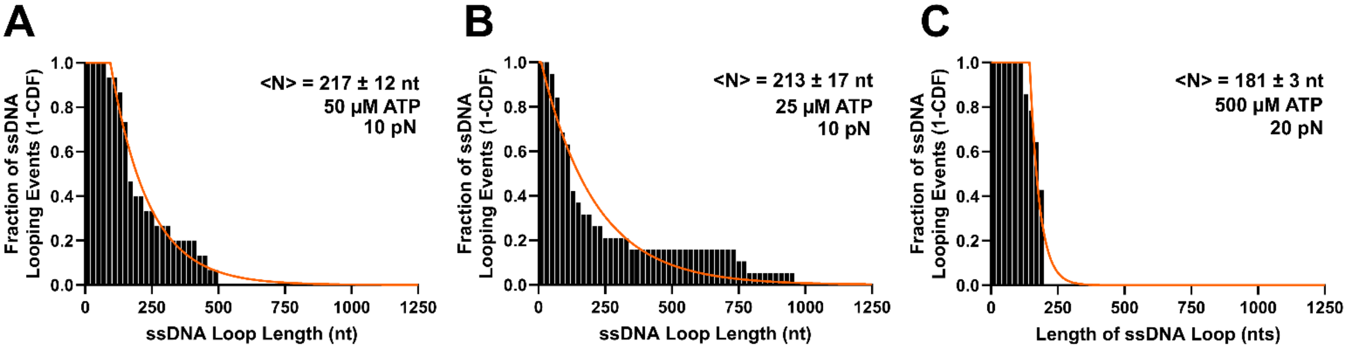


**Figure S12. Processivities of ssDNA looping by PcrA(S425C) crosslinked dimers associated with the data in Figure 2G, S8, S9, and S13.** ssDNA looping processivity of PcrA(S425C) crosslinked dimers were monitored on the 5,005 nt gapped DNA shown in Figure 2A and E. Plots of the fraction of ssDNA looping events of dimers as a function of loop length (1-CDF) were collected in Buffer T20-20, 1 mM $MgCl_2$ at 25°C and **(A)** using 50 µM ATP and 10 pN of tension (n = 16 events), **(B)** using 25 µM ATP and 10 pN of tension (n = 19 events), and **(C)** 500 µM and 20 pN of tension (n = 14 events). Data were fit with a plateau followed by a single exponential decay **(Eq. (4))**, yielding the average number of nucleotides translocated $<N>$ ($N_1+N_2=<N>$) **(Table S2)**.

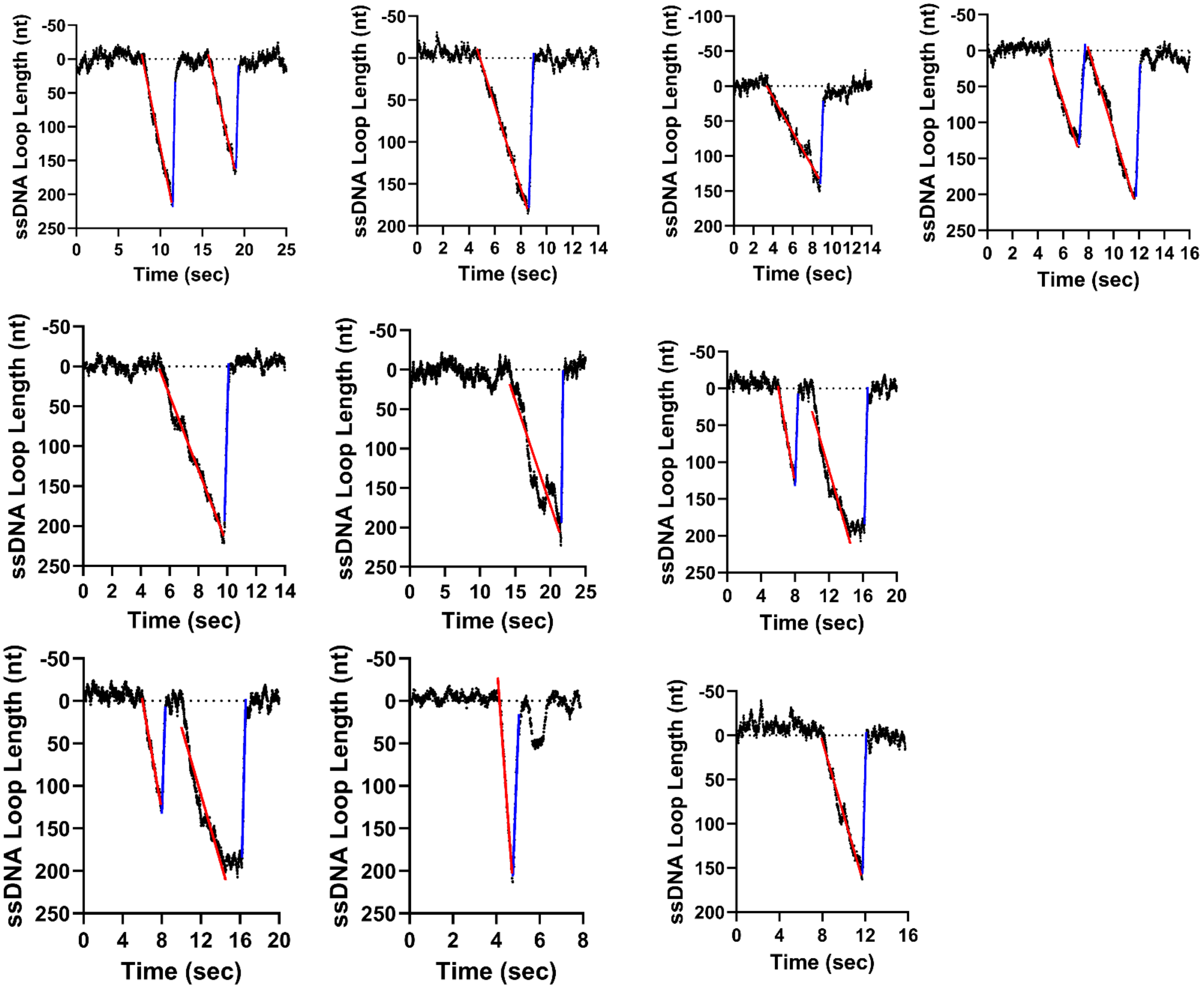


**Figure S13. Individual ssDNA looping events for PcrA(S425C) dimers at 500 µM ATP in Figure S12C and S14.** Each ssDNA looping event was obtained in Buffer T20-20, 500 µM ATP, 1 mM $MgCl_2$ at 20 pN of tension and 25°C. Red lines show the linear fits to ssDNA looping events and blue lines show linear fits to the ssDNA loop loss events.

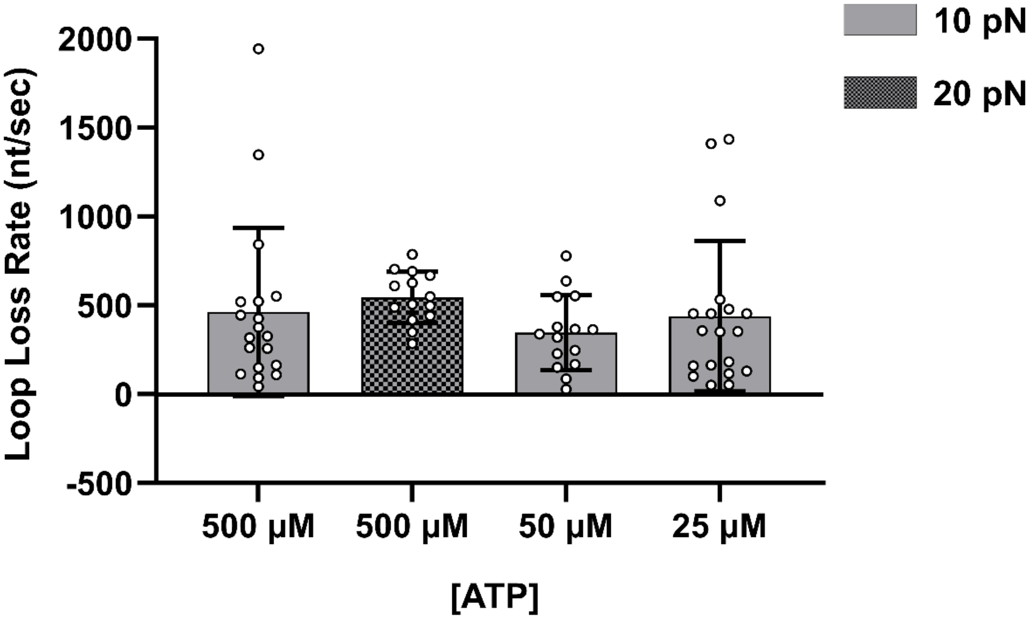


**Figure S14. Rates of ssDNA loop loss by PcrA(S425C).** Rates of ssDNA loop loss by PcrA(S425C) crosslinked dimers were determined by fitting of the data in Figures S7, S8, S9, and S13 (blue linear lines). The plot shows the mean loop loss rates by the height of the column with each individual measurement shown as a white circle and error bars are the standard deviation of the measurements. ssDNA loop loss rates are 463 ± 472 nt/sec for PcrA(S425C) dimers collected at 500 µM ATP and 10 pN of tension (n = 19 events), 544 ± 146 nt/sec at 500 µM ATP and 20 pN of tension (n = 14 events), 346 ± 210 nt/sec at 50 µM ATP and 10 pN of tension (n = 15 events), 438 ± 423 nt/sec at 25 µM ATP and 10 pN of tension (n = 19 events) in Buffer T20-20 and 1 mM $MgCl_2$ at 25°C.

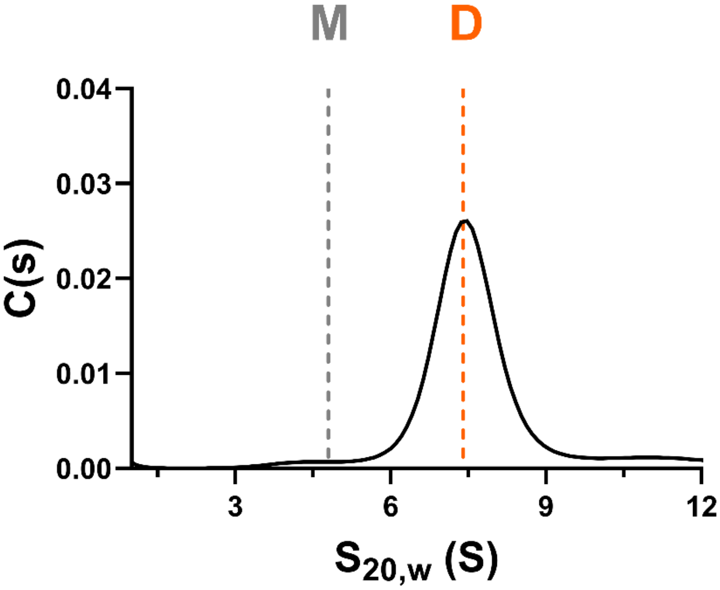


**Figure S15. Sedimentation velocity experiments of Cy3-FY-PcrA(S425C) crosslinked dimers.** Sedimentation velocity experiments (150-200 nM protein) showing Cy3-FY-PcrA(S425C) dimers used in duplex DNA unwinding and ssDNA looping experiments. Cy3-FY-PcrA(S425C) is > 97% dimeric in Buffer T20-20 at 25°C ($s_{20,w}$ = 7.43 S). Orange dashed line indicates the position of the dimer at 7.4 S and the gray dashed line indicates the position of the monomer at 4.8 S.

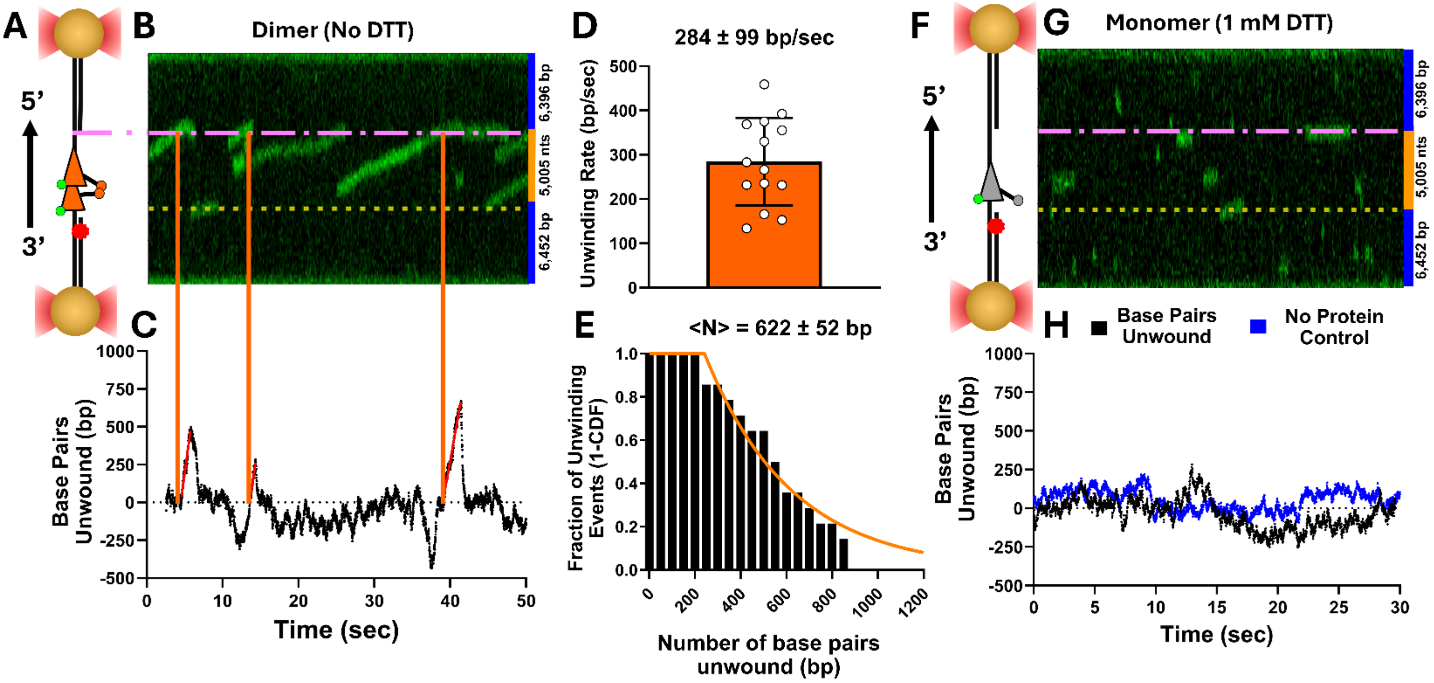


**Figure S16. Combined fluorescence and optical tweezer experiment shows crosslinked Cy3-FY-PcrA(S425C) dimers can unwind hundreds of base pairs, while monomers do not unwind DNA.** Experiments were performed with Cy3- labeled crosslinked FY-PcrA(S425C) dimers or monomers and confocal imaging utilizing a 532 nm excitation laser in single-molecule imaging buffer (500 µM ATP) at 10 pN of tension. **(A)** Schematic of ss/dsDNA substrate containing a 5,005 nt ssDNA gap used to observe duplex DNA unwinding by crosslinked PcrA dimers. **(B)** Kymographs showing DNA unwinding by three crosslinked Cy3-FY-PcrA(S425C) dimers. The orange vertical lines indicate the positions where each dimer initiates DNA unwinding at the 3’-ss/dsDNA junction (dot-dash magenta line). **(C)** Plot of the number of base pairs unwound by crosslinked PcrA dimers as a function of time and the linear fits (red lines) to determine the unwinding rates of each event. **(D)** DNA unwinding rates measured for individual crosslinked Cy3-FY-PcrA(S425C) dimers show an average rate of 284 ± 99 bp/sec (mean ± standard deviation, n = 14 events) **(Table S1)**. **(E)** Individual crosslinked Cy3-FY-PcrA(S425C) dimers can unwind an average of <N> = 622 ± 52 bp (n = 14 events) **(Table 2)**. Processivity data was fit with a plateau followed by a single exponential decay (**Eq. (4)**), yielding the average number of base pairs unwound <N> ($N_1+N_2=<N>$) **(Table S2)**. **(F)** Same gapped DNA substrate was utilized to determine the unwinding capabilities of Cy3-FY-PrcA(S425C) monomers formed through the addition of reducing agent (1 mM DTT). **(G)** Kymographs showing Cy3-FY-PcrA(S425C) monomers cannot unwind duplex DNA although they bind near the ss/dsDNA junction (dot-dash magenta line). **(H)** Plot comparing the number of base pairs unwound by monomers to a tether held at 10 pN in the absence of protein, showing Cy3-FY-PcrA(S425C) monomers cannot unwind DNA. **(B and G)** The yellow dotted line indicates the location of the 5’-ss/dsDNA junction.

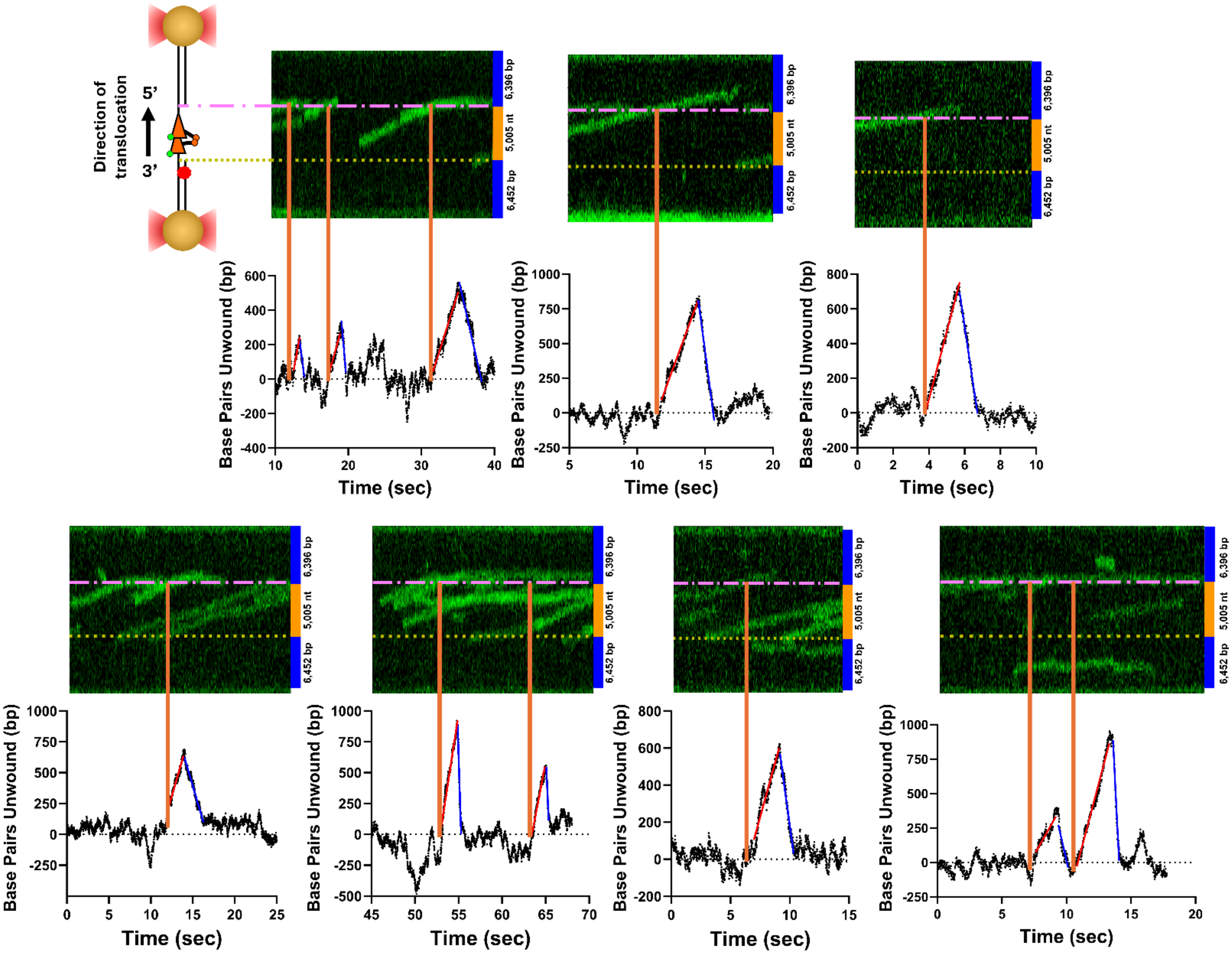


**Figure S17. Individual DNA unwinding events for FY-PcrA(S425C) Cy3-labeled dimers (data associated with Figure S16 A-E).** Each DNA unwinding event was obtained in Single Molecule Imaging Buffer (500 µM ATP) and confocal imaging utilizing a 532 nm excitation laser at 10 pN of tension and 25˚C. Red lines show the linear fits to DNA unwinding events and blue lines show linear fits to the rehybridization events. Orange vertical lines indicate the point of initiation of DNA unwinding in both the kymograph (above) and DNA unwinding analysis obtained from the change in bead position (below). The magenta dot-dashed line indicates the location of the 3’-ss/dsDNA junction, and the yellow dotted line indicates the location of the 5’-ss/dsDNA junction.

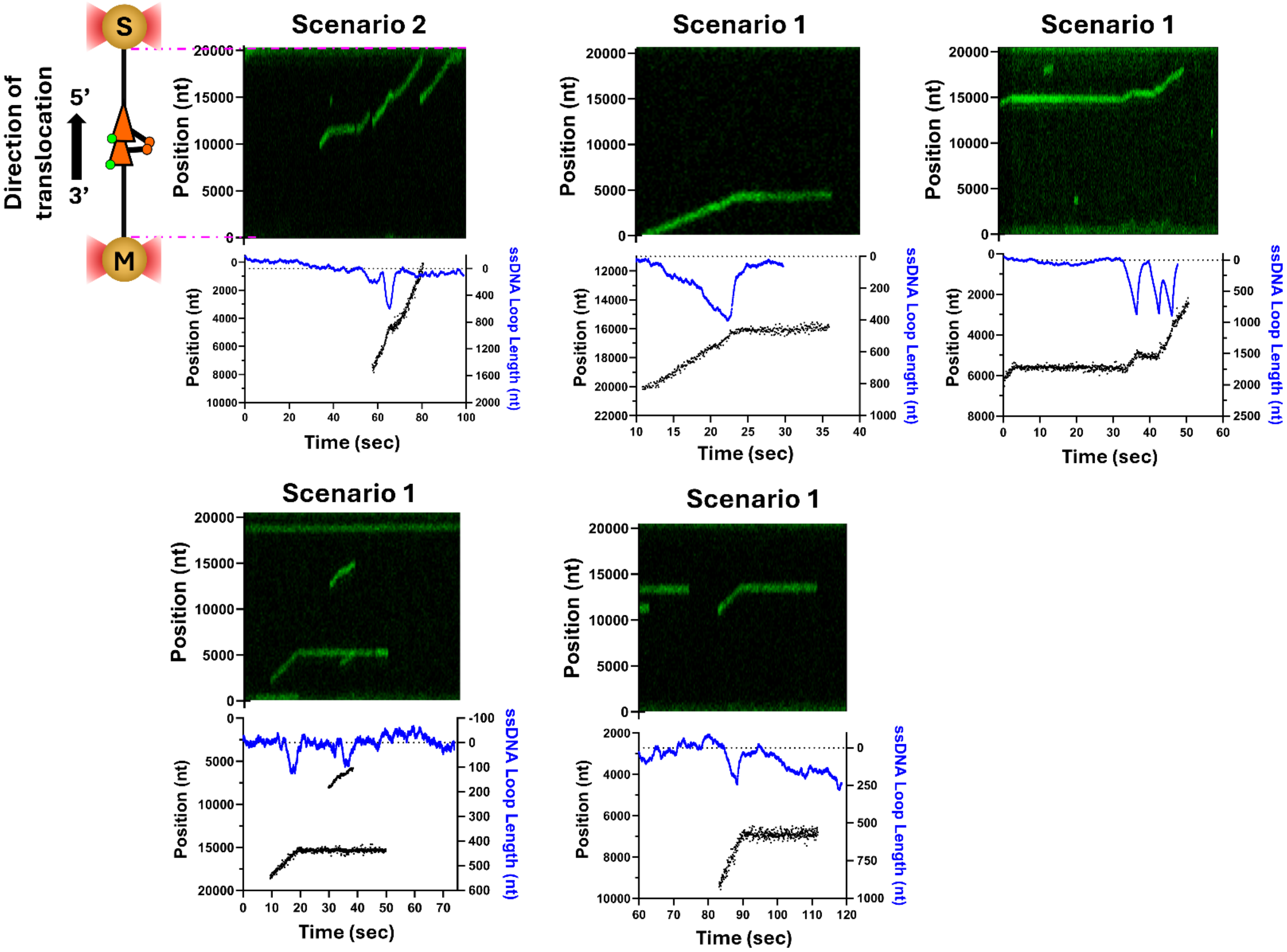


**Figure S18. Simultaneous monitoring of ssDNA translocation and DNA looping by Cy3-FY-PcrA(S425C) crosslinked dimers under 10 pN of tension.** Schematic in the upper left corner depicts the fully ssDNA, 20,452 nt in length, used in these experiments and is the same as depicted in Figure 3A. Each plot shows a kymograph of PcrA crosslinked dimers exhibiting 3’ to 5’ directional ssDNA translocation toward the static bead and ssDNA looping in Single Molecule Imaging Buffer (500 µM ATP) at 10 pN of tension and 25°C. Fluorescence detection in each kymograph was accomplished by confocal imaging utilizing a 532 nm excitation laser. Below each kymograph is the analysis of both the position of the Cy3-labeled PcrA dimer tracked by fluorescence (black) and the length of the ssDNA loop formed by the dimer (blue) determined by the motions of the mobile bead. Indicated above each plot is the scenario that describes the subunit that dissociates from ssDNA during loop loss, as defined by Figures 4B and C. Scenario 1 indicates loop loss occurs from dissociation of the trailing subunit of the dimer from ssDNA, leaving the position of the Cy3-labeled dimer unaffected. Scenario 2 indicates the leading subunit of the dimer dissociates causing the position of the dimer to move back in the 3’-direction upon ssDNA loop loss.

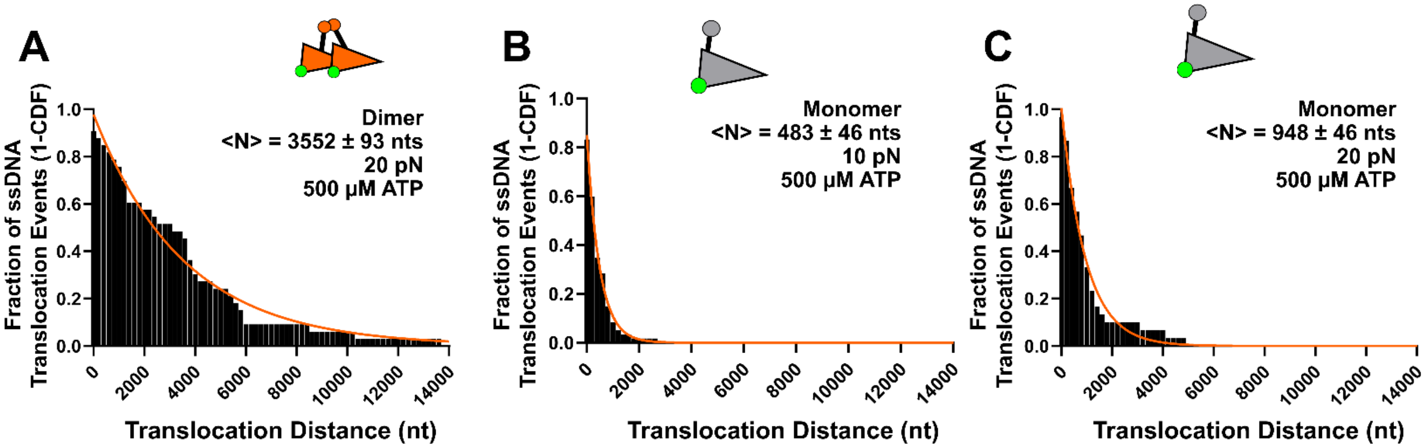


**Figure S19. Processivities of ssDNA translocation by Cy3-FY-PcrA(S425C) dimers and monomers on ssDNA under 10 pN and 20pN of tension.** ssDNA translocation was monitored on the 20,452 nt ssDNA depicted in Figure 3A in Single Molecule Imaging Buffer under 10 pN or 20pN tension for crosslinked Cy3-FY-PcrA(S425C) dimers (no DTT) and Cy3-FY-PcrA(S425C) monomers (+ 1 mM DTT). Plots of the fraction of the ssDNA translocation events of **(A)** dimers on ssDNA under 20 pN of tension (n = 37 events), **(B)** monomers on ssDNA under 10 pN of tension (n = 22 events), and (C) monomers on ssDNA under 20 pN of tension (n = 22 events) as a function of distance translocated on ssDNA (1-CDF). Data in **(A-C)** were fit with a single exponential decay **(Eq. (5))**, yielding the average number of nucleotides translocated, <N> **(Table S2)**.

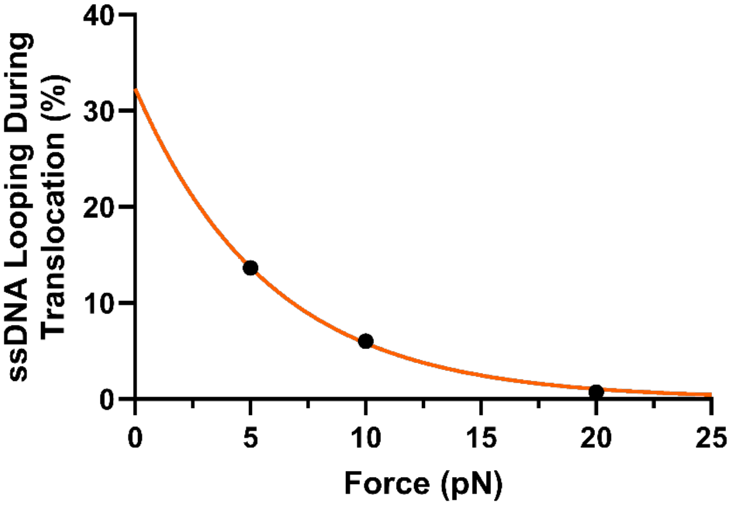


**Figure S20. Relative frequency of ssDNA looping during translocation and extrapolation to zero force.** The plot here shows the frequency of ssDNA looping time expressed as a percentage of translocation time. Data here shows loops are formed only 0.7% of the time at 20 pN, 6% at 10 pN, and 14% at 5 pN. Extrapolation of these data to zero force suggests that ssDNA loops should form ~32% of the time during dimer translocation.

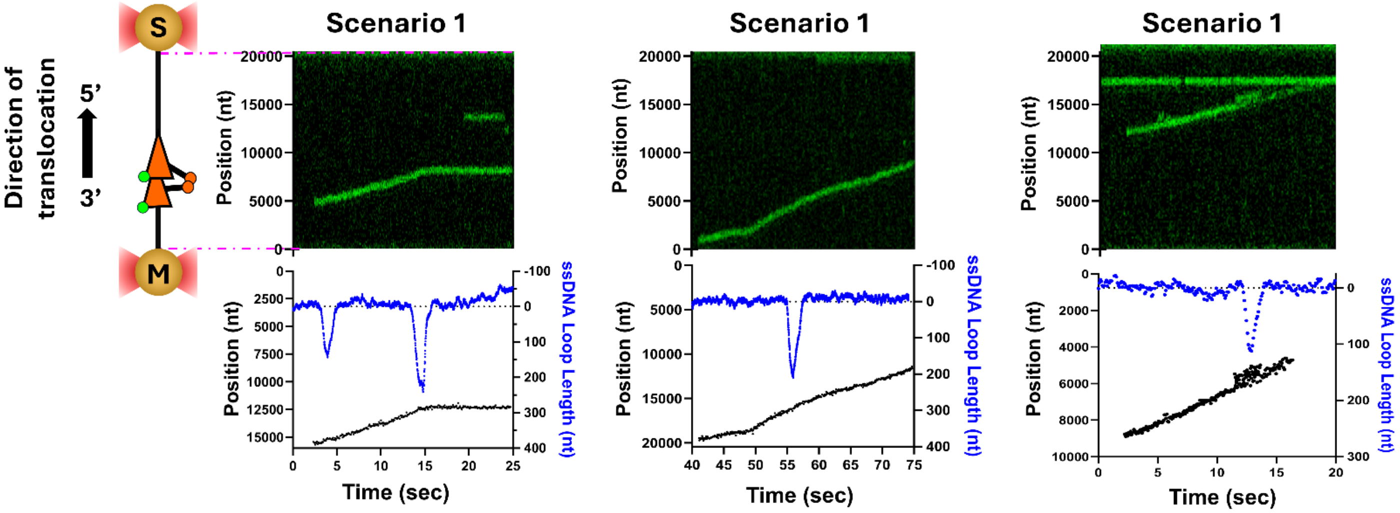


**Figure S21. Simultaneous monitoring of ssDNA translocation and DNA looping by Cy3-FY-PcrA(S425C) crosslinked dimers under 20 pN of tension.** Schematic on the left depicts the fully ssDNA, 20,452 nt in length, used in these experiments and is the same as depicted in Figure 3A. Each plot shows a kymograph of PcrA crosslinked dimers exhibiting 3’ to 5’ directional ssDNA translocation toward the static bead and ssDNA looping in Single Molecule Imaging Buffer (500 µM ATP) at 20 pN of tension and 25°C. Fluorescence detection in each kymograph was accomplished by confocal imaging utilizing a 532 nm excitation laser. Below each kymograph is the analysis of both the position of the Cy3 labeled PcrA dimer tracked by fluorescence (black) and the length of the ssDNA loop formed by the dimer (blue) determined by the motions of the mobile bead. Each loop loss event here is classified as scenario 1, as defined by Figures 4B and C, that describes the position of the Cy3-labeled dimer as being unaffected by the ssDNA loop loss due to dissociation of the trailing subunit from ssDNA.

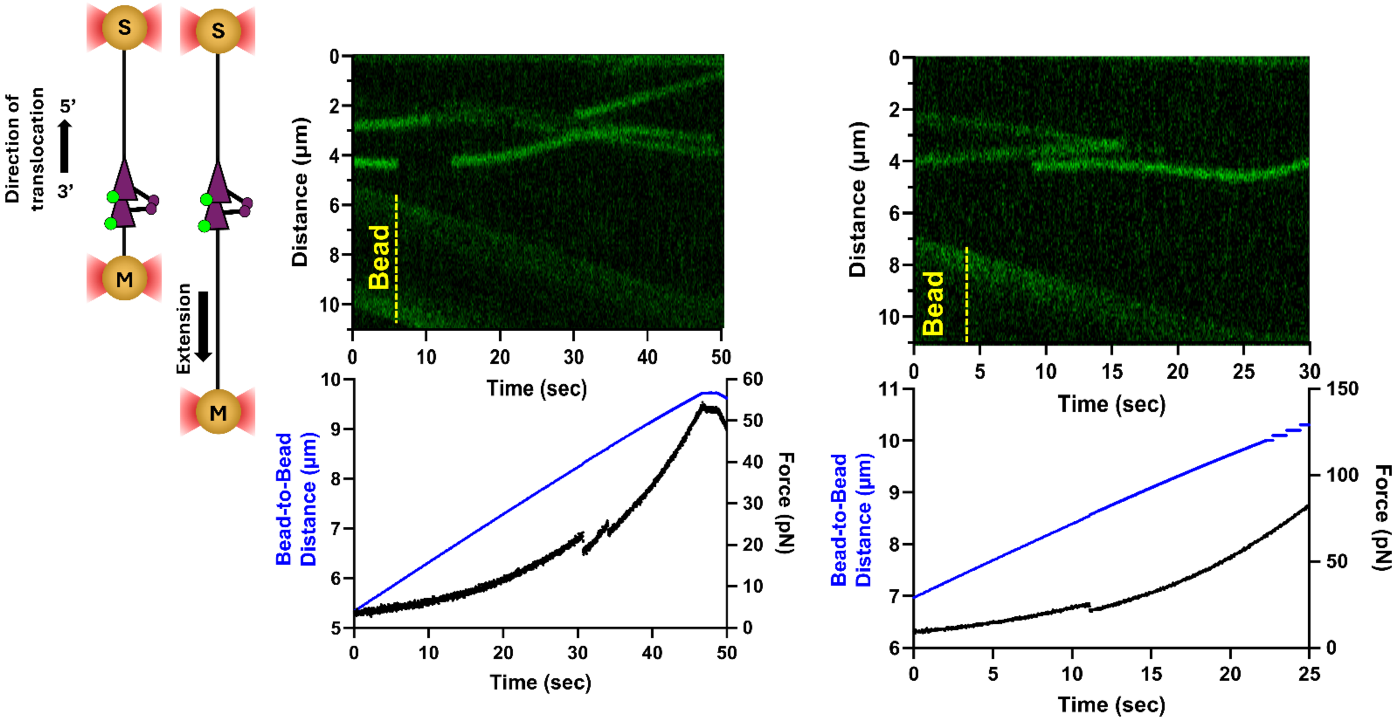


**Figure S22. Formation of ssDNA loops by Cy3-FY-UvrD(R421C).** Schematic on the left depicts the fully ssDNA, 20,452 nt in length, used in these experiments and is the same as depicted in Figure 3A. As shown in the schematic, once Cy3-FY-UvrD(R421C) dimers translocate on the ssDNA the DNA is extended at a constant rate to determine the presence of loops as detected by transient decreases in force. Both plots show kymographs of UvrD crosslinked dimers exhibiting 3’ to 5’ directional ssDNA translocation toward the static bead and ssDNA looping in Single Molecule Imaging Buffer (500 µM ATP) at 25°C while the mobile bead is distanced from the static bead at a constant rate. These force-extension curves reveal rips or transient drops in force due to the ssDNA loop loss. Fluorescence detection in each kymograph was accomplished by confocal imaging utilizing a 532 nm excitation laser.

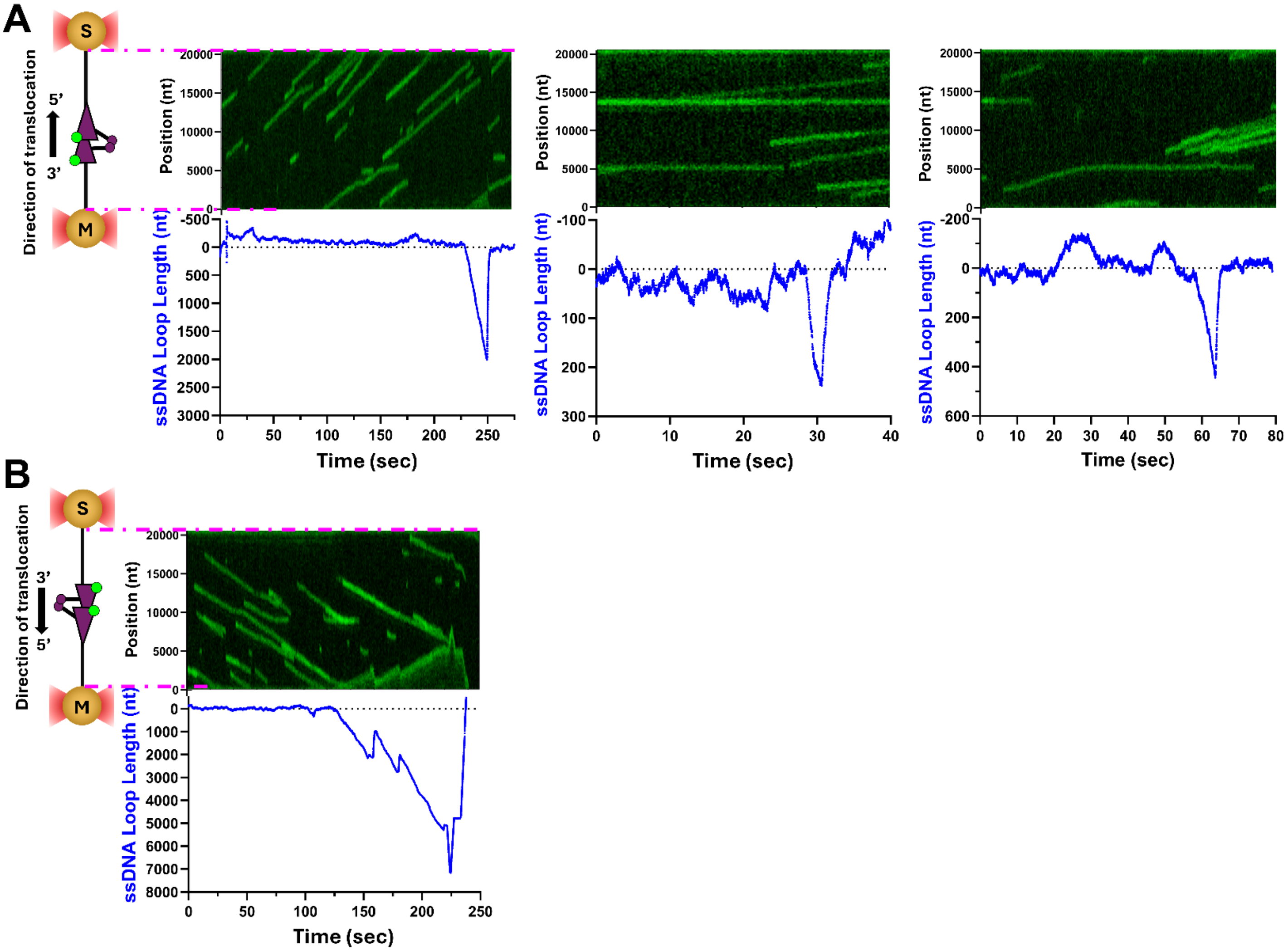


**Figure S23. Formation of ssDNA loops by Cy3-FY-UvrD(R421C).** Plots depicting the covalent Cy3-FY-UvrD(R421C) crosslinked dimers looping ssDNA. Schematics in **(A)** and **(B)** depict the fully ssDNA, 20,452 nt in length, used in these experiments and is the same as depicted in Figure 3A. Each plot shows a kymograph of UvrD crosslinked dimers exhibiting 3’ to 5’ directional ssDNA translocation toward the static bead - S **(A)** or the mobile bead - M (**B)** and ssDNA looping in Single Molecule Imaging Buffer (500 µM ATP) at 10 pN of tension and 25°C. Fluorescence imaging in each kymograph was accomplished by confocal imaging utilizing a 532 nm excitation laser. Below each kymograph is the analysis of the length of the ssDNA loop formed by the dimer(s) (blue) determined by the motions of the mobile bead.

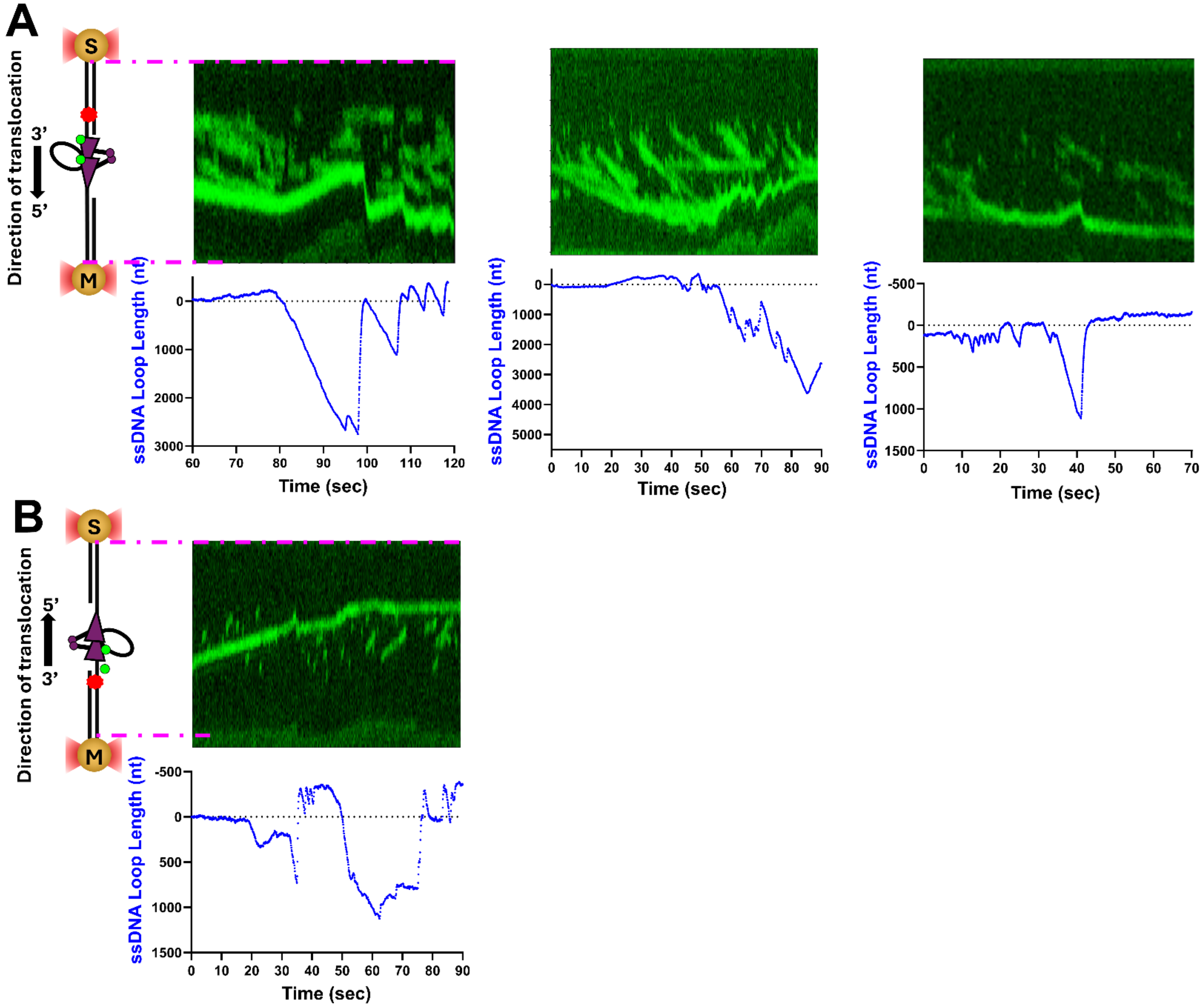


**Figure S24. Figure S22. Formation of ssDNA loops by non-covalent UvrD dimers labeled with AF555.** Plots depicting the non-covalent UvrD dimers labeled with AF555 looping ssDNA. Schematics in **(A)** and **(B)** depict the 5,005 nt gapped DNA used in these experiments and is the same as depicted in Figure 2A. Each plot shows a kymograph of UvrD crosslinked dimers exhibiting 3’ to 5’ directional ssDNA translocation toward the mobile bead - M **(A)** or the static bead - S (**B)** and ssDNA looping in Single Molecule Imaging Buffer (500 µM ATP) at 10 pN of tension and 25°C. Fluorescence imaging in each kymograph was accomplished by confocal imaging utilizing a 532 nm excitation laser. Below each kymograph is the analysis of the length of the ssDNA loop formed by the dimer(s) (blue) determined by the motions of the mobile bead.
